# Lineage-associated linker histone H1 expression patterns in healthy hematopoiesis and B-cell acute lymphoblastic leukemia

**DOI:** 10.64898/2026.12.19.775470

**Authors:** Daniel Soto-Ortiz, Raghad Shuwaikan, Marçal Vázquez-Valls, Fatima Alsultan, Vincenzo Lagani, Daniel Mouzo, Patxi San Martín-Uriz, Ana Rosa Lopez-Perez, Paula Aguirre-Ruiz, Felipe Prosper, Wolfgang Fischle, Jesper Tegner, Mikel Hernáez, Nuria Planell, Guillermo Serrano, Itziar Cenzano, David Gomez-Cabrero

## Abstract

Linker histones (H1) regulate chromatin organization, but their expression during human hematopoiesis and in B-cell acute lymphoblastic leukemia (B-ALL) remains incompletely characterized. We analyzed seven somatic H1 genes in four bone marrow single-cell RNA-sequencing datasets, including one with paired chromatin accessibility profiling, and extended our analysis to pediatric B-ALL. Aggregate H1 transcript representation was elevated in B-cell precursors and ranked highest among the evaluated cell-identity predictors. Individual genes showed distinct developmental profiles: *H1-0* was enriched in hematopoietic stem cells, whereas *H1-5* and *H1-10* increased during early B-cell differentiation. *H1-10* expression correlated with lymphoid transcriptional programs and accessibility at an upstream region containing a predicted ZBTB18-binding motif. In B-ALL, altered *H1-0* profiles in *DUX4*-rearranged and *ZNF384*-rearranged subtypes and *H1-10* profiles in hyperdiploid and *TCF3*::*PBX1* subtypes were accompanied by reduced correlations with genes in corresponding healthy co-expression modules. These findings identify variant-specific H1 expression patterns and altered transcriptional associations in B-ALL.

## Introduction

Linker histones (H1) are among the most abundant chromatin-binding proteins, associating with nucleosomes near the DNA entry and exit sites and contributing to chromatin compaction^1,2^. In humans, the seven somatic H1 variants are encoded by five cell cycle-dependent (CCD) genes (*H1-1*, *H1-2*, *H1-3*, *H1-4*, and *H1-5*) transcribed predominantly during S phase, and two cell cycle-independent (CCI) genes (*H1-0* and *H1-10*) expressed throughout the cell cycle^2^. Despite partial functional redundancy, individual H1 variants differ in their expression dynamics and genomic distributions^3,4^. This diversity raises the question of how aggregate H1 transcript representation and individual subtype expression change as cells differentiate and acquire distinct identities.

Evidence from differentiation models supports a role for H1 in cell-fate transitions. Combined depletion of three H1 subtypes impairs mouse embryonic stem cell differentiation and the efficient silencing of pluripotency genes^5^. During human pluripotent stem cell differentiation, both H1 variant expression and chromatin incorporation undergo substantial changes^6^. Within the hematopoietic system, perturbation studies further link H1 to lymphoid development. In mice, conditional knockouts of three H1 subtypes in hematopoietic cells result in de-repression of T-cell activation genes and marked reductions in mature B- and T-cell populations^7^. More recently, increased *H1-0* expression in mouse hematopoietic stem and progenitor cells was shown to favor lymphoid differentiation^8^. In human hematopoiesis, analyses of transcriptomic datasets have revealed declining *H1-0* expression during B-cell differentiation, with *H1-0*-expressing cells preferentially associated with G0/G1 cell-cycle states in early progenitor populations^9^. However, how the broader somatic H1 repertoire varies across human hematopoietic lineages, and how individual variants relate to lineage-associated transcriptional programs, remains incompletely characterized.

Human hematopoiesis provides a developmental framework for addressing these questions. The differentiation of shared stem and progenitor populations into distinct blood-cell lineages allows changes recurring across branches to be distinguished from those associated with particular lineages or developmental stages. Single-cell studies have revealed a continuum of lineage priming and commitment within hematopoietic stem and progenitor populations, enabling gene expression to be examined across progressively restricted developmental states^10^. This resolution makes it possible to examine aggregate H1 transcript representation alongside the expression profiles of individual subtypes. Paired transcriptomic and chromatin accessibility profiling further enables the examination of H1 expression alongside the accessibility of candidate regulatory regions^11^. Comparisons across independent datasets can additionally assess the reproducibility of these patterns despite differences in donor representation and experimental protocols.

Moreover, B-cell acute lymphoblastic leukemia (B-ALL) serves as a disease model to investigate whether these developmental expression patterns are maintained or disrupted. Molecularly defined B-ALL subtypes exhibit distinct transcriptional programs and varying degrees of similarity to normal hematopoietic populations, ranging from multipotent progenitor-like states to more committed B-cell precursors^12,13^. *H1-0* has been implicated in *ETV6*::*RUNX1*-positive preleukemia and B-ALL, where elevated *H1-0* expression and functional perturbation studies support its contribution to the fusion-associated transcriptional program^9^. However, whether the broader H1 repertoire retains its normal developmental expression patterns and transcriptional associations across B-ALL subtypes remains poorly understood.

Here, we characterized the expression of the seven somatic H1 genes across four human bone marrow single-cell RNA sequencing (scRNA-seq) datasets, including one with paired chromatin accessibility profiling, to examine aggregate and subtype-specific expression across hematopoietic differentiation. The prominent B-cell-associated expression of *H1-10* motivated further investigation of its co-expression programs, associated transcription factors, and candidate regulatory regions. We then extended the analysis to pediatric B-ALL to examine whether the developmental expression patterns and transcriptional associations identified in healthy cells were preserved or altered in disease. Together, these findings provide a variant-resolved transcriptomic reference for H1 expression during human hematopoiesis and identify altered developmental associations in specific B-ALL subtypes.

## Results

### Aggregate H1 transcript abundance is informative of hematopoietic cell identity

H1 linker histones shape chromatin accessibility and influence hematopoietic cell fate^1,10,11^; however, the consistency with which their transcript levels track human hematopoietic cell identity has not been fully established. To address this question, we analyzed four human bone marrow scRNA-seq datasets: Xpand^14^, Ainciburu et al.^15^, Li et al.^16^, and the Human Cell Atlas (HCA)^17^, comprising 23,466, 46,842, 16,980, and 101,587 cells, respectively, after quality control.

We integrated three CD34⁺-sorted datasets (Xpand, Ainciburu, and Li) and identified major hematopoietic populations spanning multiple lineages based on established cell type markers (Figure 1A; **Figure S1**; see Method details). These included hematopoietic stem cells (HSCs), multipotent progenitors (MPPs), common lymphoid progenitors (CLPs), pro-B cells (ProB), pre-B cells (PreB), megakaryocyte–erythroid progenitors (MEPs), erythroid progenitors (ERPs), megakaryocyte progenitors (MKPs), granulocyte–monocyte progenitors (GMPs), monocyte–dendritic progenitors (MDPs), and an eosinophil/basophil/mast cell (Eo/B/Mast) progenitor population. We analyzed the HCA dataset separately. It encompassed a broader range of hematopoietic populations, including more mature lymphoid, myeloid, and erythroid populations (**Figure 1B and Figure S1C and S1D**). We harmonized the existing HCA annotation with our own annotation by using the same cell markers as for the three integrated datasets (**Figure S1D;** see Method details). Population composition differed across datasets, with ProB cells predominating in Xpand, HSCs in Ainciburu and HCA, and GMPs in Li (**Figure 1C**). These differences allowed us to assess whether H1-associated expression patterns recurred across datasets with distinct population compositions.

**Figure 1.**
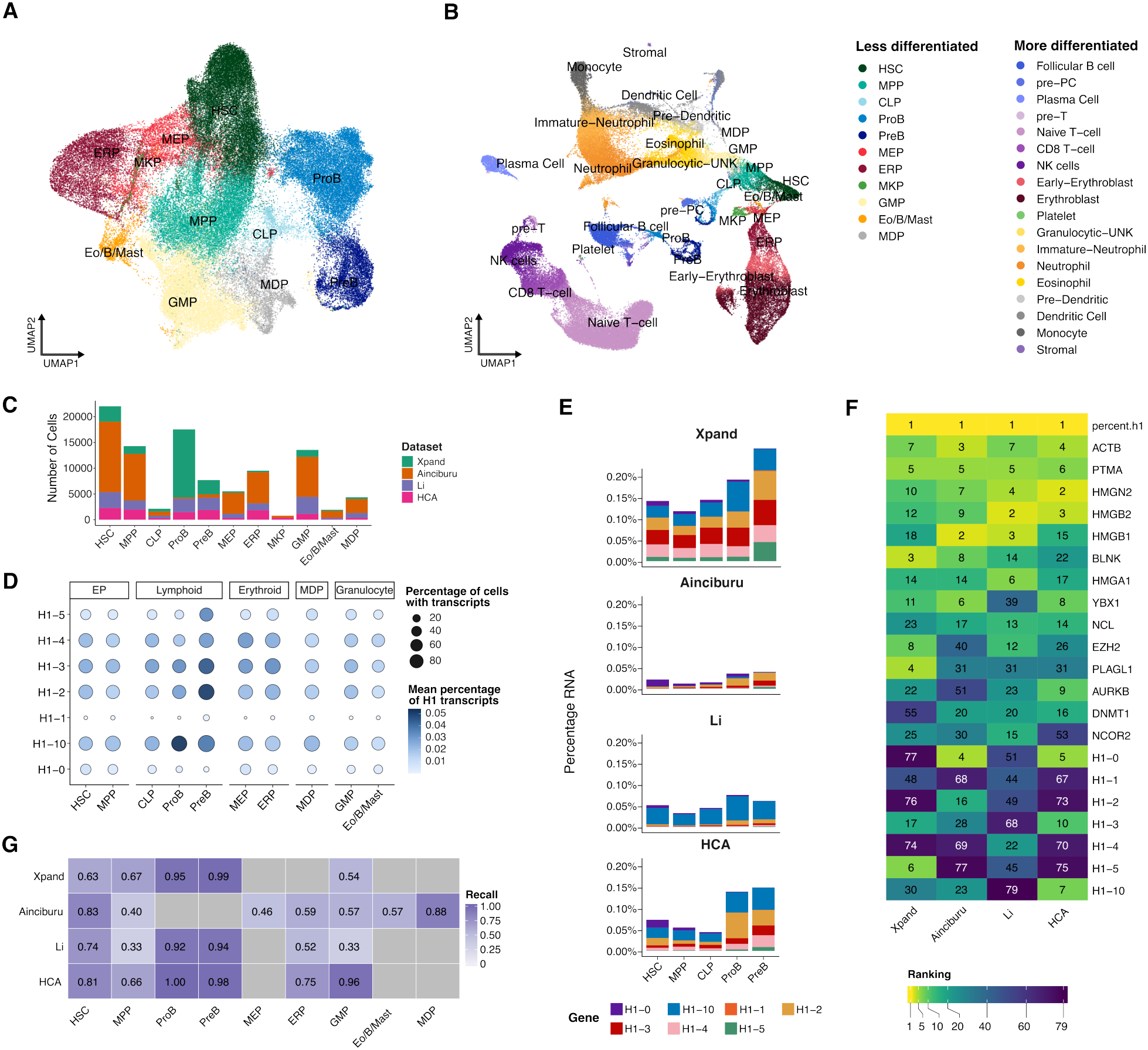
H1 histones as predictors of hematopoietic cell identity. (A) Uniform manifold approximation and projection (UMAP) of the integrated Xpand ^14^, Ainciburu ^15^, and Li ^16^ datasets, annotated by early progenitor population (HSC, MPP, CLP, ProB, PreB, MEP, ERP, MKP, GMP, Eo/B/Mast, MDP). (B) UMAP of the Human Cell Atlas (HCA)^17^ dataset, which additionally captures mature, terminally differentiated lymphoid and myeloid populations absent from the other three datasets. (C) Number of cells per shared progenitor population across the four analyzed datasets. (D) Dot plot of H1 subtype expression across lineages of hematopoietic cell populations for the Xpand dataset. Dot size represents the percentage of cells expressing each H1 variant and the mean percentage expression across all cells within each population is represented by the color intensity. (E) Percentage of transcriptome attributable to each H1 gene across the lymphoid trajectory (HSC, MPP, CLP, ProB, PreB), shown separately for each of the four datasets. (F) Permutation feature importance ranking (where 1 = most important) for cell-population classification, for percent.h1, the seven H1 genes and the top 15 non-H1 features, computed independently per dataset using random forest models. (G) Heatmap showing recall from the random forest analysis for each cell population across the four datasets. Grey tiles indicate cell populations excluded from the analysis because fewer than 100 cells passed the H1 expression filters. EP, early progenitors. HSC, hematopoietic stem cell; MPP, multipotent progenitor; CLP, common lymphoid progenitor; ProB, pro-B cell; PreB, pre-B cell; MEP, megakaryocyte–erythroid progenitor; ERP, erythroid progenitor; MKP, megakaryocyte progenitor; GMP, granulocyte–monocyte progenitor; Eo/B/Mast, eosinophil/basophil/mast cell progenitor; MDP, monocyte–dendritic progenitor. percent.h1, percentage of total detected transcript counts attributable to the seven H1 genes.

Individual H1 transcripts contributed a small fraction of total detected RNA counts, although detection frequencies varied substantially across subtypes and populations (**Figure 1D and Figure S2).** To examine their collective expression, we defined percent.h1 as the percentage of total detected RNA counts contributed by the seven H1 genes in each cell. This measure revealed a recurring increase during early B-cell differentiation (**Figure 1E**), although the precise patterns differed across datasets and lineages (**Figure S3**). In Xpand, percent.h1 increased toward PreB, whereas in Li it peaked at ProB and in HCA it was elevated in both ProB and PreB. Ainciburu showed lower values overall, but percent.h1 was similarly higher in ProB and PreB than in MPP and CLP. In contrast, non-lymphoid lineages exhibited more variable patterns (**Figure S3**).

To assess whether these expression patterns were informative of cell identity, we trained random forest classifiers independently within each dataset. We restricted model training to the 10% of cells with the highest percent.h1 within each dataset and excluded populations with fewer than 100 selected cells (see Method details). The feature panel comprised percent.h1, the seven individual H1 subtypes and a panel of genes functionally linked to H1 including established interactors, chromatin regulators^1,18–22^, as well as genes responsive to triple-H1 depletion^23^ (**Supplementary Table 2**). This design allowed us to evaluate the relative predictive importance of aggregate and individual H1 expression alongside that of H1-linked genes.

Across all four datasets, percent.h1 ranked first within the evaluated feature panel in permutation importance analysis (**Figure 1F**), indicating that aggregate H1 expression contributed more consistently to cell identity prediction than any individual H1 subtype or H1-linked gene. Among the subtypes, *H1-5* ranked highest in Xpand, whereas *H1-0* ranked highest in Ainciburu and HCA.

In Li, individual H1 subtypes showed little or no positive permutation importance (**Figure S4**). Classification performance varied across datasets and populations (**Figure 1G and Figure S4**). ProB and PreB were the best classified populations in Xpand (recall 0.95 and 0.99), Li (0.92 and 0.94), and HCA (1.00 and 0.98). In Ainciburu, where too few ProB and PreB cells passed the filters, MDP and HSC populations showed the highest recall (0.88 and 0.83).

Together, these findings show that aggregate H1 transcript abundance (percent.h1) varies across hematopoietic populations and is consistently informative of cell identity within the evaluated classification models. We therefore next examined whether individual H1 subtypes exhibit distinct expression patterns across hematopoietic lineages and differentiation stages.

### H1 subtype expression follows lineage-specific dynamics during hematopoietic differentiation

Having identified aggregate H1 transcript abundance as an informative classification feature, we next characterized how individual H1 subtypes varied across hematopoietic lineages and differentiation stages. To this end, we compared normalized pseudobulk expression profiles across the cell populations shared by all four datasets, independently for the lymphoid, erythroid, dendritic and granulocytic lineages. These comparisons revealed both shared and lineage-associated gene expression patterns, illustrated by the contrasting profiles of *H1-0*, *H1-5*, and *H1-10* (**Figure 2A and Figure S5**).

**Figure 2.**
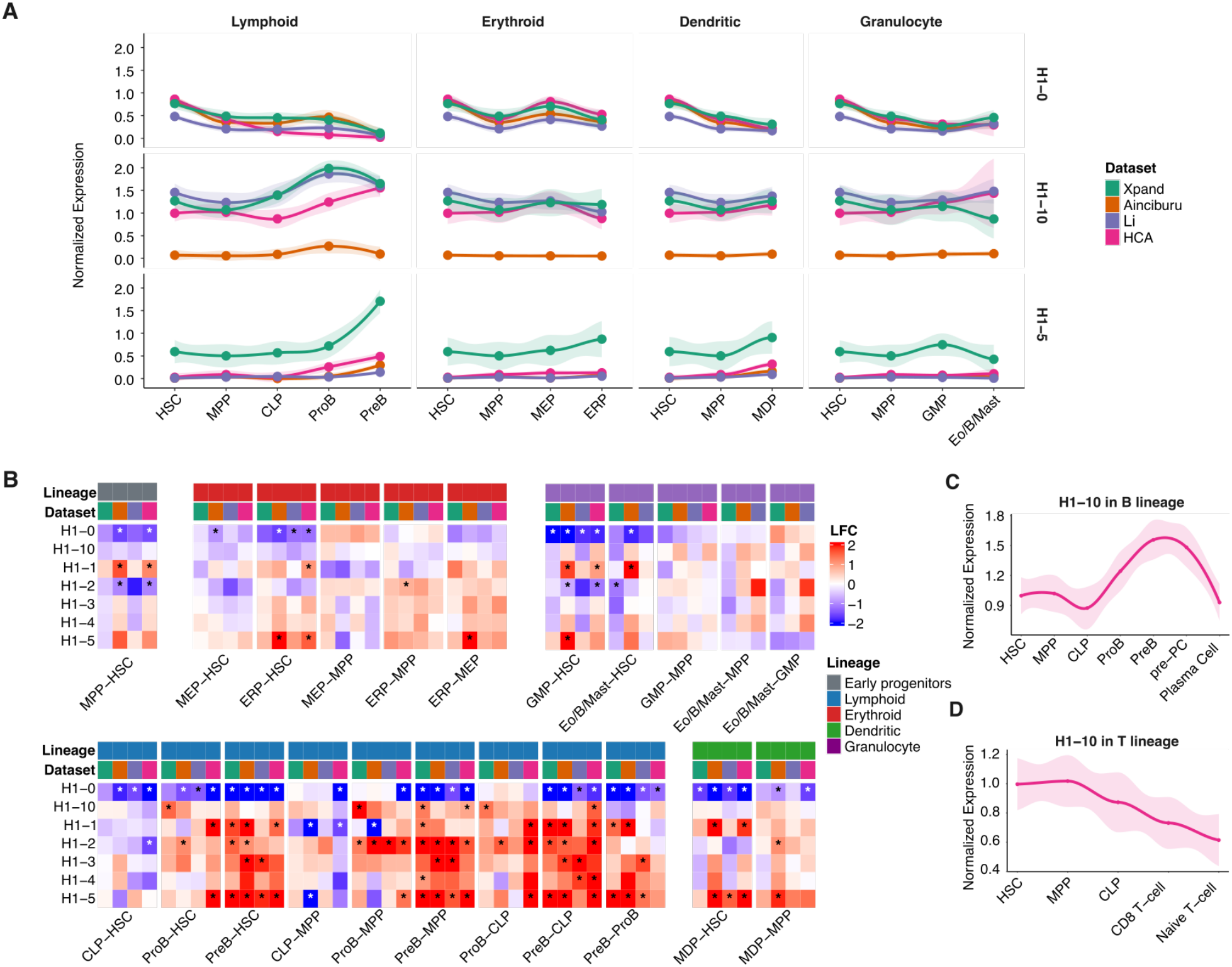
H1 subtype expression follows lineage-specific dynamics during hematopoietic differentiation. (A) Normalized expression trajectories of *H1-0*, *H1-10*, and *H1-5* across the lymphoid, erythroid, monocyte–dendritic, and granulocytic lineages. Lines represent mean expression across pseudobulk populations, and ribbons indicate 95% confidence intervals around the fitted cruve. (B) change (LFC) of individual H1 subtypes (*H1-0*, *H1-10*, *H1-1*, *H1-2*, *H1-3*, *H1-4*, *H1-5*) between the indicated progenitor and descendant populations, stratified by lineage and dataset. Asterisks (*) indicate statistically significant differential expression between the indicated progenitor and descendant cell populations. (C and D) *H1-10* expression trajectories in the Human Cell Atlas (HCA) dataset within the B-cell lineage (HSC, MPP, CLP, ProB, PreB, pre-plasma cell [pre-PC], and plasma cell) (C) and the T-cell lineage (HSC, MPP, CLP, CD8 T cell, and naïve T cell) (D). Lines represent mean expression across pseudobulk populations, and ribbons indicate 95% confidence intervals. HSC, hematopoietic stem cell; MPP, multipotent progenitor; CLP, common lymphoid progenitor; ProB, pro-B cell; PreB, pre-B cell; MEP, megakaryocyte–erythroid progenitor; ERP, erythroid progenitor; MDP, monocyte–dendritic progenitor; GMP, granulocyte–monocyte progenitor; Eo/B/Mast, eosinophil/basophil/mast cell progenitor.

*H1-0* expression was higher in HSC and lower in downstream populations across all four lineages, apart from transient increases at MEP in the erythroid branch and at Eo/B/Mast in the granulocyte branch. Pairwise comparisons supported lower *H1-0* expression in multiple downstream populations, with particularly consistent significance in comparisons of HSC with B-cell precursors, GMP and MDP. The early HSC-to-MPP decrease was significant in Ainciburu and HCA (**Figure 2B**)*. H1-5* expression, by contrast, increased towards PreB in all four datasets, most markedly in Xpand, with significant increases in multiple comparisons between PreB and earlier populations (**Figure 2B**). This increase was not restricted to the B-cell lineage. *H1-5* expression also increased towards MDP, while its expression also varied across in erythroid populations. In Xpand, expression increased towards GMP before declining at Eo/B/Mast (**Figure 2A**).

*H1-10* also exhibited a prominent B-cell-associated pattern, peaking at ProB in Xpand and Li and increasing towards PreB in HCA, with smaller and dataset-dependent changes in other lineages (**Figure 2A**). In Ainciburu, *H1-10* showed low expression across all populations (**Figure 2**A; **Figure S2**), limiting interpretation of its developmental profile. Fewer pairwise comparisons reached statistical significance for *H1-10* than for *H1-0* or *H1-5*, and those that did were confined to increases within the lymphoid lineage (**Figure 2B**). Other H1 subtypes also varied, with *H1-2* increasing towards ProB and PreB across datasets, while *H1-3* and *H1-4* showed additional population-associated changes (**Figure S5**). Thus, the increase in aggregate H1 transcript abundance during early B-cell differentiation reflects several subtypes with distinct profiles.

To examine whether the elevated *H1-10* expression observed in B-cell precursors extended to more differentiated populations, we analyzed the additional B- and T-cell populations represented in HCA. *H1-10* expression showed contrasting trajectories between the two lineages. In the B-cell lineage, *H1-10* decreased slightly at CLP, peaked at PreB, remained high in pre-plasma cells (pre-PCs) and declined in plasma cells (PCs) (**Figure 2C**). In the T-cell lineage, it declined steadily from MPP through CD8+ and naïve T cells (**Figure 2D**).

Together, these findings reveal distinct H1 subtype expression patterns across hematopoietic differentiation, with *H1-10* showing a particularly prominent B-cell-associated trajectory. We therefore investigated the transcriptional programs and candidate regulators associated with *H1-10* expression during early B-cell differentiation.

### *H1-10* expression is linked to lymphoid programs and candidate transcriptional regulators

Having observed increased *H1-10* expression during early B-cell differentiation, we identified gene co-expression modules independently across datasets and hematopoietic lineages to investigate the transcriptional programs associated with its expression (see Method details). In Xpand, the lymphoid module containing *H1-10* was enriched for lymphocyte and mononuclear cell differentiation, B-cell activation, and T-cell differentiation (**Figure 3A**). The corresponding module in Li was also enriched for lymphoid processes, including B-cell activation and B-cell receptor signaling, whereas no significant enrichment was detected in Ainciburu or HCA (**Figure S6**). These findings associate *H1-10* expression with lymphoid transcriptional programs and motivated us to identify transcription factors (TFs) whose expression was associated with *H1-10* during early B-cell differentiation.

**Figure 3.**
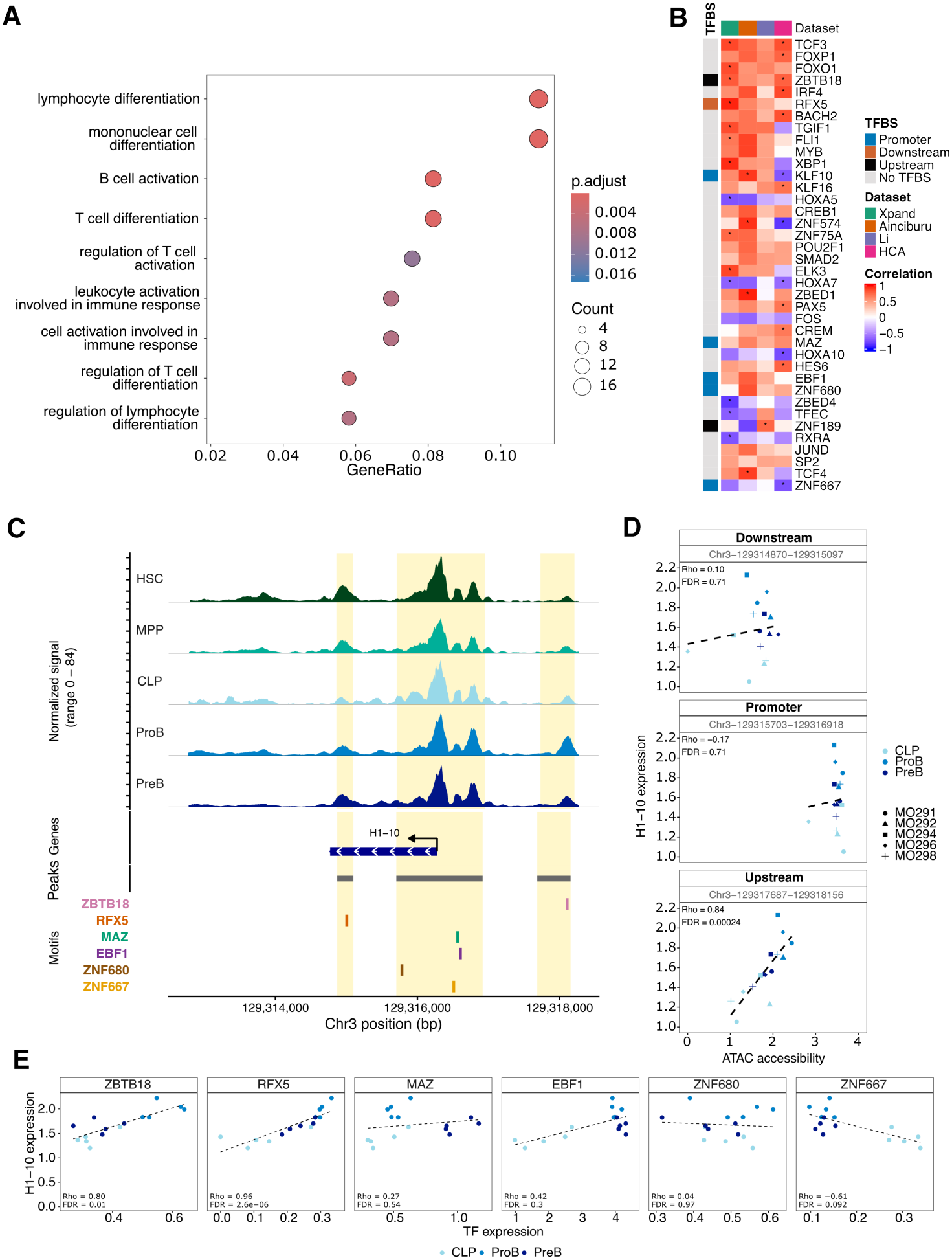
*H1-10* induction is associated with a B-cell transcription factor network. (A) Gene Ontology overrepresentation analysis of the *H1-10* co-expression module in the lymphoid compartment of the Xpand dataset. (B) Spearman correlations between *H1-10* expression and the expression of transcription factors (TFs) across CLP, ProB, and PreB populations in each of the four datasets. The TFs are ordered by their consensus rank across datasets (see Methods). Left annotations indicate whether each TF has a predicted transcription factor-binding site (TFBS) within an accessible *H1-10* peak. Asterisks indicate a false discovery rate (FDR) < 0.05. (C) Normalized assay for transposase-accessible chromatin (ATAC) fragment coverage at the *H1-10* locus along the lymphoid trajectory (HSC, MPP, CLP, ProB, and PreB) in the Xpand single-cell multiome dataset. Below the coverage tracks are the *H1-10* gene, with an arrow indicating the transcription start site (TSS) and direction of transcription; the called peaks, highlighted in yellow across all tracks; and the predicted motif sites for the six TFs shown in (E) that fall within these peaks. (D) *H1-10* pseudobulk expression plotted against the accessibility of each *H1-10* peak (downstream, promoter, and upstream; genomic coordinates are shown above each panel) in CLP, ProB, and PreB populations from the Xpand dataset. Each point represents one donor × cell-population pseudobulk. Points are colored by cell population and shaped by donor. Dashed lines indicate linear fits. The Spearman rank-correlation coefficient (ρ) and FDR are shown in each panel. (E) *H1-10* pseudobulk expression plotted against the expression of TFs with a predicted binding site in an *H1-10* peak (*ZBTB18*, *RFX5*, *MAZ*, *EBF1*, *ZNF680*, and *ZNF667*) in CLP, ProB, and PreB populations from the Xpand dataset. Each point represents one donor × cell-population pseudobulk and is colored by cell population. Dashed lines indicate linear fits. Spearman ρ and FDR are shown in each panel. HCA, Human Cell Atlas; HSC, hematopoietic stem cell; MPP, multipotent progenitor; CLP, common lymphoid progenitor; ProB, pro-B cell; PreB, pre-B cell; Chr3, chromosome 3; bp, base pairs.

To identify TFs associated with *H1-10* expression, we computed Spearman correlations between *H1-10* and the expression of TFs from the JASPAR2024 database^24^ across sample–population pseudobulks representing CLP, ProB, and PreB cells, independently for each dataset. TFs were subsequently ranked using a consensus approach that accounted for correlation strength, statistical significance, and directional consistency across datasets (see Method details). Most of the top-ranked TFs showed positive correlations with *H1-10* and included established regulators of B-cell development, such as *TCF3*, *FOXP1*, *FOXO1*, *IRF4*, and *MYB* (**Figure 3B**), although the magnitude and significance of these correlations varied across datasets.

To identify candidate regulatory regions associated with this expression pattern, we examined chromatin accessibility at the *H1-10* locus using the single-cell assay for transposase-accessible chromatin with sequencing (scATAC-seq) data from the Xpand multiome dataset. Three accessible regions were identified: the promoter, an upstream region approximately 1.6 kb upstream of the transcription start site (TSS), and an intragenic region approximately 1.3 kb downstream of the TSS (**Figure 3C**). The promoter was already accessible in HSCs, and its accessibility was not significantly correlated with *H1-10* expression across donor–population pseudobulks representing CLP, ProB, and PreB cells (Spearman ρ = −0.17, false discovery rate [FDR] = 0.71). Similarly, accessibility of the downstream region showed no significant correlation with *H1-10* expression (ρ = 0.10, FDR = 0.71). In contrast, accessibility of the upstream region peaked in ProB cells and was strongly positively correlated with *H1-10* expression (ρ = 0.84, FDR < 0.001; **Figure 3D**). In the erythroid, granulocyte and monocyte–dendritic lineages, the promoter showed a similar accessibility profile, whereas accessibility of the upstream region remained low across all populations **(Figure S7)**.

Given the association between upstream-region accessibility and *H1-10* expression, we next examined the region for predicted TF-binding sites to identify potential regulators. Motif analysis identified a predicted ZBTB18 binding site within this upstream region. *ZBTB18* expression correlated positively with *H1-10* across all four datasets, reaching significance in Xpand (ρ = 0.80, FDR = 0.01, **Figure 3E**) and HCA (ρ = 0.78; FDR = 0.003), but not in Ainciburu (ρ = 0.57) or Li (ρ = 0.47) (**Figure S8**). Among TFs with predicted sites in other accessible regions, *RFX5*, which has a predicted site in the downstream region, correlated more strongly with *H1-10* in Xpand (ρ = 0.96, FDR < 0.001), but this correlation was not significant in the other datasets, and accessibility of its region was not associated with *H1-10* expression. None of the TFs with predicted sites in the promoter (*MAZ, EBF1, ZNF680*, and *ZNF667*) showed significant correlations with *H1-10* in Xpand (**Figure 3E**).

Together, these results associate *H1-10* with lymphoid transcriptional programs and identify an upstream accessible region containing a predicted ZBTB18 motif as a candidate regulatory element.

### Altered H1 expression and co-expression patterns in B-cell acute lymphoblastic leukemia subtypes

To examine whether the H1 expression patterns and transcriptional associations identified during healthy hematopoiesis were preserved in a disease context, we analyzed a scRNA-seq dataset of malignant blasts from 51 diagnostic pediatric B-ALL bone marrow samples^12^. After removing non-malignant cells (**Figure S9),** we mapped each blast to the most transcriptionally similar population in a healthy reference constructed by integrating three CD34⁺-sorted datasets, representing early hematopoietic populations (**Figure S10**). These assignments reflect transcriptional similarity rather than the developmental origin of the malignant blasts. Following cell and patient inclusion criteria, subtype-level expression analyses included 46 patients across ten molecular subtypes (see Method details).

As in healthy cells, individual H1 transcripts accounted for a small proportion of total RNA counts, but their detection frequencies varied substantially. *H1-10* was detected in 88–96% of cells across mapped populations, compared with fewer than 10% for *H1-1* (**Figure S11A).** Patient-balanced percent.h1 ranged from approximately 0.21% to 0.64% across subtype–population groups (**Figure 4A).** In eight of the ten B-ALL subtypes analyzed, percent.h1 was higher in ProB- or PreB-mapped blasts than in those mapped to earlier hematopoietic populations. The two exceptions were Hyperdiploid, with relatively high percent.h1 in HSC- and MPP-mapped populations, a decrease at CLP, and a partial increase at ProB and PreB, and *TCF3*::*PBX1,* in which percent.h1 remained comparatively stable across CLP-, ProB-, and PreB-mapped populations. These two subtypes were also those in which *H1-10* deviated most from the healthy profile (see below). *H1-10* contributed the largest proportion of aggregate H1 expression in most groups. Consistent with these population-associated differences, subtype-specific random forest models ranked percent.h1 first among the evaluated features in seven of nine evaluable subtypes and among the top five in the remaining two (**Figures S11A and S11B).**

**Figure 4.**
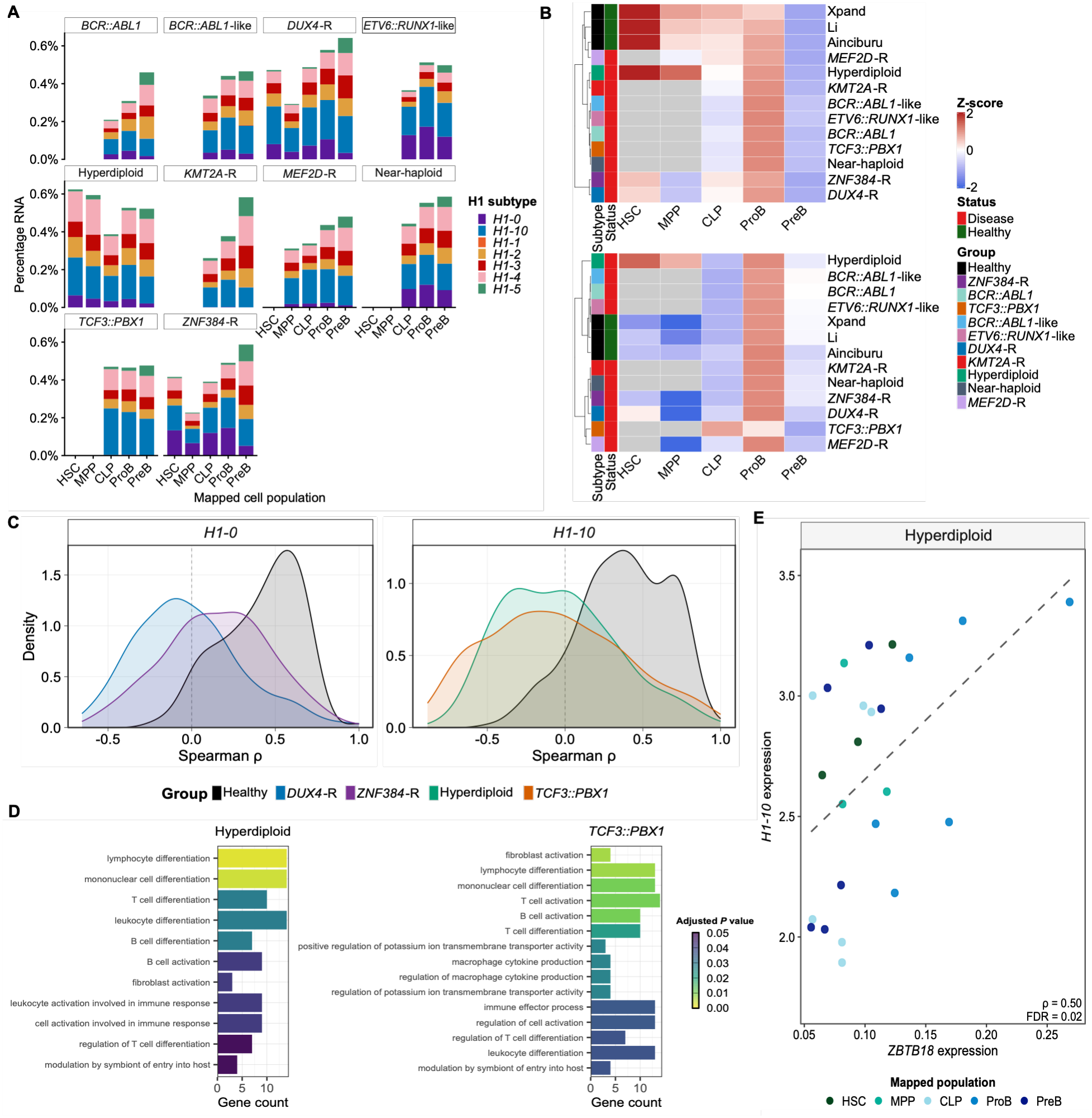
H1 transcript abundance and subtype-specific disruption of H1-associated expression and gene-coordination programs in B-ALL. (A) Patient-balanced mean abundance of seven H1 transcripts, expressed as a percentage of total RNA counts across reference-mapped developmental populations in each B-ALL subtype. Stacked-bar height represents aggregate H1 abundance, and colors indicate individual H1 transcripts. Only combinations meeting the cell and patient inclusion criteria are shown. **(B)** Heatmaps of scaled mean pseudobulk expression of *H1-0* (up) and *H1-10* (down) across three healthy hematopoietic datasets and ten B-ALL subtypes. Rows represent healthy datasets or B-ALL subtypes, and columns represent developmental populations. For each gene, scaling parameters (mean and standard deviation) were calculated independently for each row using the three developmental populations common to all groups (CLP, ProB, and PreB) and subsequently applied to all available populations within that row. Red and blue indicate relatively higher and lower expression, respectively, while gray indicates unavailable or insufficiently represented combinations. Side annotations identify group and disease status, and dendrograms show hierarchical clustering of scaled expression profiles (C) Distributions of Spearman correlations between each H1 transcript and genes in its corresponding healthy co-expression module. *H1-0* correlations are shown for healthy datasets combined, *DUX4*-R and *ZNF384*-R. *H1-10* correlations are shown for healthy datasets combined, Hyperdiploid and *TCF3*::PBX1 B-ALL. Dashed lines indicate ρ = 0. (D) GO:BP enrichment among *H1-10* module genes with reduced coordination in Hyperdiploid and *TCF3*::PBX1 B-ALL relative to the healthy reference. Reduced coordination was defined as Δρ < −0.3. Bar length indicates gene count, and color represents the adjusted P value, with yellow indicating lower values. (E) Association between *ZBTB18* and *H1-10* expression in Hyperdiploid B-ALL. Points represent patient and mapped-population pseudobulks, colors indicate mapped populations, and the dashed line represents a linear fit. The Spearman correlation and BH-adjusted FDR are reported. Abbreviations: B-ALL, B-cell acute lymphoblastic leukemia; BH, Benjamini-Hochberg; CLP, common lymphoid progenitor; FDR, false discovery rate; GO:BP, Gene Ontology Biological Process; HSC, hematopoietic stem cell; MPP, multipotent progenitor; PreB, pre-B cell; ProB, pro-B cell; ρ, Spearman rank-correlation coefficient. -R, rearranged; TF, transcription factor.

We next compared the relative expression profiles of individual H1 variants between healthy datasets and B-ALL subtypes. The CCD H1 subtypes showed variable expression patterns, with healthy datasets not consistently clustering together (**Figure S11**). Nevertheless, these variants generally retained a relative increase toward PreB across B-ALL subtypes. In contrast, the healthy datasets clustered together for both CCI variants, *H1-0* and *H1-10*, indicating more consistent relative expression profiles across populations (**Figure 4B**). Compared with healthy patterns, *H1-0* showed pronounced differences in *DUX4*-rearranged (*DUX4*-R) and *ZNF384*-rearranged (*ZNF384*-R) B-ALL, where relative expression was highest in ProB-mapped blasts, whereas the healthy datasets showed the highest expression in HSCs. *H1-10* also showed contrasting profiles in Hyperdiploid and *TCF3*::*PBX1* subtypes. Hyperdiploid showed relatively elevated expression already in HSC- and MPP-mapped blasts, whereas in *TCF3*::*PBX1* the highest relative expression occurred in CLP-mapped blasts, compared with ProB in the healthy datasets.

Focusing on these four B-ALL subtypes, we next examined whether the expression-profile differences coincided with altered correlations between *H1-0* or *H1-10* and genes in their corresponding healthy co-expression modules. For each module gene, we computed the difference in correlation coefficients between each B-ALL subtype and the mean across three healthy datasets (Δρ = ρ_B-ALL_ − mean ρ_healthy_; see Method details). Most module genes showed lower correlations with their corresponding H1 variant in these comparisons (**Figure 4C**). Of 164 *H1-0* module genes, 87.0% in *DUX4*-R and 78.8% in *ZNF384*-R showed lower correlations with *H1-0* than in the healthy reference (median Δρ = −0.453 and −0.269, respectively), with 119 genes showing decreases in both subtypes. Similarly, of 198 *H1-10* module genes, 84.9% in Hyperdiploid and 82.4% in *TCF3*::*PBX1* had lower correlations with *H1-10* (median Δρ = −0.452 and −0.428, respectively), and 150 genes showed lower correlations in both subtypes (**Figures 4C and S13A**). Genes with lower correlations with *H1-10* (Δρ < −0.3) were enriched for lymphocyte and leukocyte differentiation and lymphocyte activation (**Figure 4D**) and included regulators of lymphoid development such as *IRF4*, *LEF1*, *TCF3*, *POU2AF1*, *BLNK* and *RAG2* (**Figure S13B**).

Finally, we examined whether the positive association between *ZBTB18* and *H1-10* observed during healthy B-cell differentiation was retained in Hyperdiploid and *TCF3*::*PBX1* B-ALL. In Hyperdiploid B-ALL, *ZBTB18* expression remained significantly positively correlated with *H1-10* across patient–population pseudobulks (ρ = 0.50, FDR = 0.02; **Figure 4E**), and the corresponding estimate in *TCF3*::PBX1 B-ALL was also positive but did not reach statistical significance (ρ = 0.29, FDR = 0.34; **Figure S14**).

Together, these findings show that the developmental expression patterns and transcriptional associations of *H1-0* and *H1-10* differ in selected B-ALL subtypes, while the positive ZBTB18–*H1-10* association remains detectable in Hyperdiploid B-ALL.

## Discussion

Linker histones are established regulators of chromatin organization and transcriptional activity, but how their expression varies as human hematopoietic cells acquire distinct lineage identities remains poorly characterized^2,7^. Our analysis of four single-cell datasets identified recurring associations between H1 transcript abundance and hematopoietic cell identity, with a prominent increase in aggregate H1 expression during early B-cell differentiation. Within the H1-focused feature panels and selected cells with relatively high H1 expression, ‘percent.h1’ ranked first in all four classification models. Its consistent contribution across datasets with different cellular compositions supports the relevance of aggregate H1 expression as a population-associated feature. Understanding this association requires considering the distinct expression patterns of individual H1 subtypes.

The contrasting subtype profiles are consistent with previous observations that H1 variant composition changes during differentiation^6^. *H1-0* expression was relatively high in HSCs and lower in many downstream populations. Although *H1-0* accumulation has been associated with differentiation in models of human pluripotency^6^ , our observations align with the more frequent detection of *H1-0* protein in CD34⁺ than in CD34⁻ human bone marrow cells^25^. The potential relevance of *H1-0* to early hematopoiesis is further supported by the finding that increasing its abundance in mouse hematopoietic stem and progenitor cells favored lymphoid differentiation^8^ . These observations emphasize the importance of cellular context when interpreting H1 expression. By contrast, *H1-5* increased toward PreB cells across all four datasets and varied in other lineages. Its coupling to DNA replication suggests that differences in proliferation may contribute to this broader pattern. *H1-10* showed a prominent association with early B-cell differentiation, providing a basis for investigating the transcriptional programs and candidate regulatory elements linked to its expression.

The inclusion of mature lymphoid populations in the HCA dataset provided further context for the developmental pattern of *H1-10* expression. Expression remained elevated in plasma cell precursors but was lower in mature plasma cells and T-cell populations, suggesting that *H1-10* expression is associated with specific developmental states rather than lymphoid identity per se. Co-expression with genes involved in lymphoid development and B-cell activation provided additional support in Xpand and Li, although this functional enrichment was not detected in Ainciburu or HCA. We therefore interpret the enrichment as supporting context rather than a uniformly reproduced feature. Associations with TFs involved in B-cell development, including *TCF3*, *FOXP1* and *MYB*, further connected *H1-10* expression to these developmental programs 26,27 . These findings raise the question of whether *H1-10* primarily tracks the early B-cell program or also contributes to the chromatin changes that accompany it.

The chromatin accessibility analysis identified a candidate upstream element through which *H1-10* expression might be regulated. Its promoter was accessible from early progenitor stages, but promoter accessibility did not significantly correlate with expression. Accessibility of the upstream region, in contrast, tracked *H1-10* expression across early B-cell populations. The predicted *ZBTB18* binding site within this region, together with positive *ZBTB18–H1-10* expression correlations in all four datasets, significant in Xpand and HCA, prioritizes *ZBTB18* for further investigation. *ZBTB18* has an established role later in B-cell development, where it limits plasma-cell differentiation by repressing class I PI3K regulatory subunits ^28^ . Whether it also influences *H1-10* expression in early precursors remains unresolved: both genes could respond to shared developmental signals without a direct regulatory relationship. Testing *ZBTB18* binding at the upstream region and measuring the effects of perturbing *ZBTB18* or the region itself would help distinguish these possibilities.

The healthy developmental reference also provided a framework for examining whether these H1-associated patterns differed in B-ALL. Mapping leukemic cells to transcriptionally similar healthy populations allowed us to place H1 expression within the developmental heterogeneity of B-ALL molecular subtypes ^12^ . The relative expression profiles of *H1-0* differed in *DUX4*-R and *ZNF384*-R, whereas those of *H1-10* differed in Hyperdiploid and *TCF3::PBX1* B-ALL. Across these comparisons, most genes in the corresponding healthy co-expression modules had lower correlations with the relevant H1 subtype in leukemia. For *H1-10*, genes with lower correlations were enriched in lymphoid differentiation and activation, connecting these differences to the B-cell programs identified in healthy cells. Such changes may reflect altered transcriptional regulation, differences in the developmental states represented within mapped populations, or both. Within this broader variation, a positive association between *ZBTB18* and *H1-10* was also detected in Hyperdiploid B-ALL, extending this candidate association to a disease setting.

Previous functional studies provide context for these observations. Jepsen et al.^9^ demonstrated that *H1-0* contributes to the transcriptional program of ETV6::RUNX1 B-ALL, while Yusufova et al. ^29^ showed that H1 loss can promote B-cell lymphoma through chromatin reorganization and derepression of developmental programs. Our study provides a developmental reference for H1 subtype expression in human hematopoiesis and identifies altered expression profiles and transcriptional associations in selected B-ALL subtypes. This reference prioritizes the candidate upstream element and *ZBTB18* for testing how *H1-10* expression is regulated during B-cell differentiation and whether these relationships extend to leukemia.

### Limitations of the study

Several limitations should be considered when interpreting these findings. First, our analyses rely primarily on transcript-level measurements, which do not necessarily reflect H1 protein abundance or chromatin incorporation. Moreover, poly(A)-based scRNA-seq may underrepresent CCD H1 transcripts, which typically lack poly(A) tails and undergo non-polyadenylated 3′-end processing^30^. Consequently, their capture efficiency may vary across scRNA-seq protocols and cellular states present across the datasets used in this project. Although recurring expression patterns across independent datasets support their reproducibility, gene- and cell-state-dependent capture biases cannot be excluded. Additionally, the cell cycle-dependent expression of these transcripts may also influence the observed patterns. Thus, aggregate H1 transcript abundance does not represent total cellular H1 content. We also restricted classification analyses to cells with relatively high H1 expression and evaluated an H1-focused feature panel, limiting the generalizability of the predictive findings. Because training and test sets were separated at the cell level without grouping by donor or patient, model performance did not establish generalization to independent individuals.

Second, we inferred developmental patterns from transcriptionally annotated populations rather than directly observed differentiation trajectories. Although the use of independent datasets supported reproducibility, differences in sample composition and experimental protocols may influence the observed associations. For example, *H1-10* was detected at low levels in all Ainciburu populations. Similarly, mapping B-ALL cells to healthy populations reflects transcriptional similarity rather than developmental origin, and differences in cellular composition or patient heterogeneity may contribute to the altered H1-associated correlations. Correlations in both healthy and leukemic samples were also estimated from a limited number of pseudobulk profiles, which may reduce their precision. In addition, the B-ALL cohort comprised only pediatric diagnostic samples, and the findings may not extend to adult or relapsed disease.

Finally, the regulatory relationships identified remain correlative. Chromatin accessibility was analyzed in a single multiome dataset from five donors, so the association between the upstream region and *H1-10* expression relies on a small number of pseudobulks. In addition, TF correlations and motif predictions do not establish direct binding or regulation. Future studies combining H1 protein profiling, *ZBTB18* binding assays and functional perturbations will be needed to determine whether the observed associations contribute to normal hematopoietic differentiation or to leukemic transcriptional states.

## Resource Availability

### Lead contact

Further information and requests for resources should be directed to and will be fulfilled by the lead contact, Dr. David Gomez-Cabrero.

### Materials availability

This study did not generate new unique reagents.

### Data and code availability

- This study reanalyzed previously generated human single-cell datasets from Xpand^14^, Ainciburu et al.^15^, Li et al.^16^, the Human Cell Atlas (HCA)^17^, and Iacobucci et al.^12^ Dataset accession numbers and access links are provided in the key resources table. Access to sequencing data deposited in the European Genome-phenome Archive (EGA) is subject to controlled-access procedures.
- All original code used to perform the analyses reported in this study has been deposited on GitHub (https://github.com/dasotortiz/H1_Bone_Marrow_Project) and will be publicly available as of the date of publication.
- Any additional information required to reanalyze the data reported in this paper is available from the lead contact upon request.

## STAR★Methods

### Key resources table

| **REAGENT or RESOURCE** | **SOURCE** | **IDENTIFIER** |
|---|---|---|
| **Deposited data** |  |  |
| Xpand bone marrow scRNA-seq and paired scATAC-seq | Planell et al.<sup>14</sup> | EGA: EGAS50000000750; EGAD50000001108 (controlled access)<br>https://ega-archive.org/studies/EGAS50000000750 |
| Ainciburu healthy bone marrow scRNA-seq | Ainciburu et al.<sup>15</sup> | GEO: GSE180298<br>https://www.ncbi.nlm.nih.gov/geo/query/acc.cgi?acc=GSE180298 |
| Li healthy bone marrow scRNA-seq | Li et al.<sup>16</sup> | GEO: GSE189161<br>https://www.ncbi.nlm.nih.gov/geo/query/acc.cgi?acc=GSE189161 |
| Human Cell Atlas bone marrow scRNA-seq<br>Donors: MantonBM1, MantonBM2, MantonBM3, MantonBM4, MantonBM5, MantonBM6, MantonBM7, MantonBM8 | Hay et al. <sup>17</sup> | Published HCA bone marrow portal;<br>https://www.altanalyze.org/ICGS/HCA/splash.php<br>HCA count matrices download: https://explore.data.humancellatlas.org/projects/cc95ff89-2e68-4a08-a234-480eca21ce79/project-matrices |
| Pediatric B-ALL scRNA-seq | Iacobucci et al. <sup>12</sup> | GEO: GSE241405; raw sequencing: EGA EGAS00001007512<br>https://www.ncbi.nlm.nih.gov/geo/query/acc.cgi?acc=GSE241405 |
| JASPAR2024 CORE vertebrate TF-binding profiles | Rauluseviciute et al.<sup>24</sup> | JASPAR2024<br>https://jaspar.elixir.no/ |
| Human reference genome GRCh38 | Genome Reference Consortium | GRCh38; genome sequence package and gene annotation release<br>https://www.ncbi.nlm.nih.gov/grc/human |
| Human reference genome GRCh38 annotation | GENCODE consortium | GRCh38; gene annotation release 38<br>https://www.gencodegenes.org/human/release_38.html |
| DISCO cell annotation resource | Li et al.<sup>7</sup> | DISCO<br>https://www.immunesinglecell.org/ |
| LT-HSC and ST-HSC gene signatures used with AUCell | Mende et al.<sup>31</sup> | https://doi.org/10.1182/blood.2021013450 |
| **REAGENT or RESOURCE** | **SOURCE** | **IDENTIFIER** |
| **Software and algorithms** |  |  |
| R 4.3.2 (healthy RNA and ATAC), 4.2.2 (B-ALL RNA), and 4.4.1 (B-ALL enrichment) | R Core Team<sup>32</sup> | R<br>https://www.r-project.org/ |
| Python 3.9.16 (healthy) and 3.11.16 (B-ALL classification) | Python Software Foundation | Python<br>https://www.python.org/ |
| Seurat 5.1.0 (healthy RNA), 5.5.0 (Xpand ATAC), and 5.4.0 (B-ALL RNA) | Hao et al.<sup>33</sup> | Seurat<br>https://satijalab.org/seurat/ |
| scDblFinder 1.16.0 (healthy) and 1.12.0 (B-ALL) | Germain et al. <sup>34</sup> | scDblFinder<br>https://bioconductor.org/packages/scDblFinder/ |
| AUCell 1.24.0 | Aibar et al. <sup>35</sup> | AUCell<br>https://bioconductor.org/packages/AUCell/ |
| scikit-learn 1.6.0 (healthy) and 1.9.1 (B-ALL) | Pedregosa et al.<sup>36</sup> | scikit-learn<br>https://scikit-learn.org/ |
| imbalanced-learn 0.12.4 (healthy) and 0.14.2 (B-ALL) | Lemaître et al.<sup>37</sup> | imbalanced-learn<br>https://imbalanced-learn.org/ |
| edgeR 4.0.16 | Robinson et al.<sup>38</sup> | edgeR<br>https://bioconductor.org/packages/edgeR/ |
| limma 3.58.1 | Ritchie et al.<sup>39</sup> | limma<br>https://bioconductor.org/packages/limma/ |
| Monocle 3 1.4.26 | Cao et al.<sup>40</sup> | Monocle 3<br>https://cole-trapnell-lab.github.io/monocle3/ |
| clusterProfiler 4.10.1 (healthy) and 4.12.6 (B-ALL) | Yu et al.<sup>41</sup> | clusterProfiler<br>https://bioconductor.org/packages/clusterProfiler/ |
| Signac 1.17.1 | Stuart et al.<sup>42</sup> | Signac<br>https://stuartlab.org/signac/ |
| org.Hs.eg.db 3.19.1<br>(B-ALL enrichment) | Carlson<sup>43</sup> | org.Hs.eg.db<br>https://bioconductor.org/packages/org.Hs.eg.db/ |
| motifmatchr 1.32.0 | Schep<sup>44</sup> | motifmatchr<br>https://bioconductor.org/packages/motifmatchr |
| BSgenome.Hsapiens.NCBI.GRCh38 1.32.1000 | The Bioconductor Dev Team<sup>45</sup> | BSgenome.Hsapiens.NCBI.GRCh38<br>https://bioconductor.org/packages/BSgenome.Hsapiens.NCBI.GRCh38/ |
| **REAGENT or RESOURCE** | **SOURCE** | **IDENTIFIER** |
| TFBSTools 1.48.0 | Tan & Lenhard<sup>46</sup> | TFBSTools<br>https://bioconductor.org/packages/TFBSTools/<br>https://bioconductor.org/packages/release/data/annotation/html/BSgenome.Hsapiens.NCBI.GRCh38.html |
| ComplexHeatmap 2.14.0 | Gu et al.<sup>47</sup> | ComplexHeatmap<br>https://bioconductor.org/packages/ComplexHeatmap/ |
| Original analysis scripts | This paper | https://github.com/dasotortiz/H1_Bone_Marrow_Project |

### Experimental model and study participant details

This study involved the computational reanalysis of previously published human bone marrow single-cell datasets. No new participants were recruited, biological samples collected, or sequencing experiments performed. Ethical approvals and informed consent procedures are described in the original publications. Dataset accessions are provided in the key resources table, and cohort characteristics, including available demographic information, are summarized in **Supplementary Table 1**.

### Healthy hematopoietic cohorts

Four human bone marrow scRNA-seq datasets were analyzed: Xpand^14^, Ainciburu et al. ^15^, Li et al. 16, and the HCA^17^, comprising 5, 6, 14, and 8 samples, respectively. Xpand, Ainciburu, and Li comprised CD34⁺-enriched hematopoietic populations, whereas HCA additionally included mature hematopoietic populations. The chromatin accessibility modality of the Xpand single-cell multiome dataset was also analyzed.

### Pediatric B-ALL cohort

Of the 89 samples in the scRNA-seq dataset published by Iacobucci et al.12, 51 diagnostic bone marrow samples from pediatric patients with standard-risk or high-risk B-ALL were selected for analysis.

## Method details

### XPAND single-nucleus multiome data generation and primary processing

#### Sample origin and data acquisition

The XPAND project provided gene expression and chromatin accessibility data from five healthy human bone marrow donors (MO291, MO292, MO294, MO296, and MO298), as previously described by Planell and colleagues^14^ . The material analyzed here was obtained from fresh bone marrow aspirates. The paired single-cell multiome assay was performed on CD34⁺ hematopoietic cells. The sequencing data are deposited in the European Genome-phenome Archive (EGA) under controlled access (study EGAS50000000750; dataset EGAD50000001108).

#### Nuclei isolation and multiome library preparation

For samples profiled with the paired multiome assay, nuclei were prepared using the Chromium Next GEM Single Cell Multiome ATAC + Gene Expression workflow (10x Genomics; CG000365 RevC and CG000338 RevF). As reported by Planell et al. (2025), 100,000 CD34⁺ cells were lysed for 2 min; 16,100 nuclei were transposed and loaded on the Chromium X instrument, targeting 10,000 nuclei. Nucleus-specific barcodes linked transposed DNA and cDNA, from which separate dual-indexed chromatin accessibility and gene expression libraries were constructed.

#### Library sequencing and primary processing

The published multiome protocol reports sequencing on an Illumina NextSeq 2000, with at least 20,000 reads per nucleus for gene expression and 25,000 reads per nucleus for chromatin accessibility. The reported RNA library read configuration was 28/90 cycles (Read 1/Read 2) with 10 cycles for each index; the ATAC configuration was 50/49 cycles with 8 and 24 cycles for i7 and i5, respectively. Sequencing was performed in a NextSeq 2000 (Illumina) at a depth of at least 20,000 reads/nucleus for gene expression (Read1: 28; Read2: 90; i7 index: 10; i5 index: 10) and 25,000 reads/nucleus for chromatin profiling (Read1: 50; Read2: 49; i7 index: 8; i5 index: 24). Sequencing files were demultiplexed using mkfastq and gene expression and ATAC count matrices were generated with the count pipeline of Cell Ranger ARC (v2.0.2; 10x Genomics), using the 10x Genomics GRCh38 version 43 human genome (Ensembl 109) reference.

#### Healthy scRNA-seq preprocessing and integration

Healthy scRNA-seq data were analyzed in R^32^ using Seurat^33^ and scDblFinder^34^. Dataset-specific quality-control criteria were applied based on doublet detection, mitochondrial transcript content, numbers of detected genes, and total RNA counts. For Ainciburu, filtering thresholds were defined individually for each sample. For Li, cells were retained if they contained more than 500 total RNA counts, had mitochondrial transcript content below 10%, and had numbers of detected genes above the sample-specific 10th percentile. The same filtering criteria was applied to the HCA dataset. For Xpand, cells with mitochondrial transcript content exceeding 20% or total RNA counts outside the 10th–90th percentile range were excluded. Following quality control, 23,466, 46,842, 16,980, and 101,587 cells were retained for Xpand, Ainciburu, Li, and HCA, respectively.

Gene-expression counts were normalized to 10,000 counts per cell and log1p-transformed. The 2,000 most variable genes were identified, expression values were scaled, and principal component analysis (PCA) was performed using 30 components. Xpand, Ainciburu, and Li were integrated using reciprocal PCA (RPCA) to construct a healthy early hematopoietic reference. Clustering was performed using the Louvain algorithm at a resolution of 0.2 on a shared nearest-neighbor graph, and uniform manifold approximation and projection (UMAP) was used for visualization. The eight HCA donors were integrated separately using the same RPCA approach, with UMAP computed from the first 30 integrated dimensions.

#### Healthy hematopoietic cell annotation

Clusters in the integrated healthy reference were annotated using established hematopoietic marker genes from published single-cell studies and the DISCO resource^15,48,49^ (**Figure S1B**). Hematopoietic stem cell (HSC) identity was further assessed using AUCell^35^ to score HSC-associated gene signatures from Mende et al.^31^. Existing HCA population annotations were harmonized with those of the integrated reference using the same marker gene panel (Figures S**1C and** S**1D**).

#### H1 transcript quantification in healthy hematopoiesis

Seven somatic linker histone H1 genes were examined: *H1-0*, *H1-1*, *H1-2*, *H1-3*, *H1-4*, *H1-5*, and *H1-10*. Individual and aggregate H1 transcript abundance were calculated as the percentage of total RNA counts per cell corresponding to each H1 gene and to all seven H1 genes (percent.h1), respectively. Detection frequency was calculated as the percentage of cells within each annotated population with nonzero counts for the corresponding gene.

#### Random forest classification in healthy hematopoiesis

Random forest (RF) classifiers were implemented in Python using scikit-learn^36^ and imbalanced-learn^37^. Within each healthy dataset, the top 10% of cells ranked by aggregate H1 transcript abundance (percent.h1) were retained, excluding populations with fewer than 100 selected cells. Predictors included percent.h1, the seven individual H1 subtypes and a panel of genes functionally linked to H1 including established interactors, chromatin regulators^1,18–22^, as well as genes responsive to triple-H1 depletion^23^ (**Supplementary Table 2**).

Separate classifiers were trained for each dataset using selected hematopoietic populations. Cells were randomly partitioned into training (75%) and test (25%) sets without donor grouping. Random undersampling was applied to the training set to balance population representation, and RF classifiers comprising 150 decision trees were trained on the balanced data. Classification performance was assessed using population-specific recall on the held-out test set. Predictor importance was quantified as the mean decrease in test-set classification accuracy following random permutation of each predictor over 10 repeats. A random seed of 42 was used throughout model training and evaluation.

#### Pseudobulk differential expression analysis in healthy hematopoiesis

Pseudobulk expression profiles were generated independently for each dataset by aggregating raw expression counts by biological sample and annotated cell population using Seurat^33^. Counts were normalized using edgeR^38^ and transformed to log₂ counts per million (CPM) with a prior count of 3. Differential expression between cell populations was assessed using limma-trend with robust empirical Bayes moderation^39^. All pairwise developmental comparisons were performed within the lymphoid, erythroid, monocyte–dendritic, and granulocytic lineages. Differential-expression thresholds are specified under Quantification and statistical analysis.

#### H1 co-expression module identification

Gene co-expression modules were identified independently for each healthy dataset and hematopoietic lineage using Monocle 3 ^40^. Principal graphs were learned from the integrated UMAP embeddings and rooted in the HSC population. Genes exhibiting significant spatial expression autocorrelation along the principal graph were identified using Moran’s I (q < 0.05). Selected genes were grouped into co-expression modules using community detection following PCA-based dimensionality reduction with 50 components and a module resolution of 0.01. Core histone genes were excluded across all four datasets to examine the co-expression patterns of cell-cycle-dependent H1 genes independently of the broader histone transcriptional program. The *H1-10*- and *H1-0*-associated modules identified in Xpand (modules 21 and 28, respectively) were selected for subsequent comparative analyses in B-ALL.

#### GO enrichment of healthy H1 co-expression modules

Gene Ontology (GO) overrepresentation analysis was performed on co-expression modules containing H1 genes using clusterProfiler^41^ and human gene annotations from org.Hs.eg.db ^43^. Enrichment was assessed for Biological Process terms, with multiple-testing correction performed using the Benjamini–Hochberg method. A P-value cutoff of 0.05 and a q-value cutoff of 0.2 were applied.

#### *H1-10*–TF expression correlations in healthy hematopoiesis

Associations between *H1-10* and transcription factor (TF) expression were evaluated independently in each healthy dataset across CLP, ProB, and PreB populations. Biological samples containing at least 30 cells in each population were retained, and datasets with fewer than three eligible samples were excluded. Pseudobulk counts were normalized to 10,000 counts per profile and log1p-transformed. Spearman correlations were calculated between *H1-10* and TFs represented in JASPAR2024^24^.

Within each dataset, TFs were ranked by absolute correlation strength, prioritizing statistically significant associations (FDR < 0.05). A consensus ranking was obtained by calculating the geometric mean of the dataset-specific ranks and penalizing inconsistent correlation directions across datasets. TFs exhibiting significant negative correlations in any dataset were excluded from the final *H1-10* correlation heatmap.

#### Xpand scATAC-seq preprocessing

Chromatin accessibility profiles from the Xpand single-nuclei multiome dataset were processed using Signac^42^. All ATAC peaks were retained for latent semantic indexing (LSI), which involved term frequency–inverse document frequency (TF-IDF) normalization followed by singular value decomposition. Graph-based clustering using the smart local moving (SLM) algorithm and UMAP visualization were performed using LSI components 2–30, excluding the first component due to its association with sequencing depth. Cell population annotations were derived from the paired scRNA-seq modality.

#### TF motif annotation and *H1-10* locus definition

ATAC peaks were annotated for predicted TF-binding motifs using Signac ^42^, motif profiles from the JASPAR2024 CORE vertebrate collection ^24^, and genomic sequences from the GRCh38 human reference genome. The genomic coordinates of individual motif matches were identified using motifmatchr ^44^. Heterodimer motifs were excluded from individual TF-binding site assignments.

The *H1-10* locus was defined as the annotated gene body extended by 2 kb on either side. The promoter was defined as the region spanning −1,000 to +200 bp relative to the transcription start site (TSS; chr3:129,316,286, negative strand).

Three ATAC peaks overlapped the locus and were classified according to their position relative to the TSS: a promoter-associated peak, an upstream peak approximately 1.6 kb from the TSS, and an intragenic peak approximately 1.3 kb downstream of the TSS. A predicted TF-binding site was recorded when at least one corresponding motif match was entirely contained within the boundaries of the respective peak.

#### Chromatin accessibility and RNA–ATAC correlations at the *H1-10* locus

Normalized ATAC fragment coverage across the *H1-10* locus was visualized using Signac for the lymphoid, erythroid, monocyte–dendritic, and granulocytic lineages. Coverage profiles were displayed alongside gene annotations, ATAC peaks, and predicted TF-binding sites within the three locus-associated peaks (Figures **3**C and S**7**).

Associations between *H1-10* expression and chromatin accessibility were evaluated across CLP, ProB, and PreB populations. Donor–population combinations containing fewer than 30 cells and populations represented by fewer than three eligible donors were excluded.

Pseudobulk gene-expression profiles were generated by aggregating raw counts by donor and cell population using Seurat. Spearman correlations between *H1-10* expression and chromatin accessibility at each of the three locus-associated peaks were calculated across the retained pseudobulk profiles.

#### B-ALL RNA processing and cell selection

B-ALL scRNA-seq data were processed using Seurat^33^ and scDblFinder^34^. Doublets were identified independently for each sample. Cells classified as singlets, with mitochondrial transcript content below 10% and between 301 and 6,999 detected genes, were retained, resulting in 349,769 cells. Expression counts were log-normalized, and the 2,000 most variable genes were identified. Expression values were scaled without covariate regression, and the first 30 principal components were used for graph construction and UMAP visualization.

Cells were clustered at a resolution of 0.1. Cell identities were assessed using established hematopoietic marker genes^17,51^ and cluster composition across patients and molecular subtypes (Figure S9). One heterogeneous cluster was subclustered at the same resolution to distinguish a subtype-specific malignant population from non-malignant monocytes. Following the exclusion of putative non-malignant B cells, erythroid cells, monocytes, plasma cells, and T/NK cells, 302,020 putative malignant B-ALL cells were retained.

#### Mapping B-ALL to healthy hematopoiesis

B-ALL cells were projected onto the integrated Xpand–Ainciburu–Li healthy reference using Seurat’s anchor-based reference mapping approach. Transfer anchors were identified using the first 30 principal components of the reference, and each cell was assigned the developmental label with the highest prediction score, without applying a minimum score threshold. Transferred labels were evaluated using established hematopoietic markers (**Figure S10**). Subsequent analyses focused on cells mapped to HSC, MPP, CLP, ProB, and PreB populations. These labels reflect transcriptional similarity to healthy hematopoietic populations rather than the developmental origin of malignant cells.

#### H1 transcript quantification in B-ALL

Individual and aggregate H1 transcript abundance and detection frequencies were calculated as described for the healthy datasets. Patient–population combinations containing fewer than 30 cells were excluded. Mapped populations represented by fewer than three patients within a molecular subtype were removed, and only subtypes containing at least three eligible populations were retained. H1 transcript abundance was averaged within each patient–population combination and subsequently across patients within each subtype–population combination, ensuring equal patient representation. These criteria retained 223,350 cells from 46 patients across 10 molecular subtypes.

#### Random forest classification in B-ALL

RF classification was performed using the same predictor panel and modeling strategy described for the healthy datasets. In contrast to the healthy analysis, cells were selected based on percent.h1 exceeding the 90th percentile within each mapped population. Gene-expression predictors were normalized and scaled, whereas percent.h1 was retained on its original percentage scale.

Classifiers were trained on pooled B-ALL cells and independently within molecular subtypes to predict HSC, MPP, CLP, ProB, and PreB labels. Subtype-specific models were fitted only when at least two populations contained more than 100 selected cells. Nine subtype-specific models were generated, with KMT2A-R excluded because only one population met the inclusion criterion.

Training and test sets were generated by random cell-level partitioning (75% and 25%, respectively; seed = 42), without patient grouping or stratification. Random undersampling, model training, and permutation importance analysis were performed as described for the healthy datasets. Classification performance and predictor importance were evaluated on the held-out test sets (**Figure S11**).

#### Pseudobulk profiles for healthy–B-ALL comparisons

For comparative expression analyses, raw counts were aggregated by biological sample and annotated or mapped cell population independently for Xpand, Ainciburu, Li, and B-ALL. Pseudobulks containing fewer than 30 cells and dataset–population or subtype–population combinations represented by fewer than three biological samples were excluded. Aggregated counts were normalized to 10,000 counts per profile and log1p-transformed.

#### Comparative H1 developmental expression heatmaps

For each H1 gene, normalized pseudobulk expression was averaged across biological samples within each developmental population. Expression profiles were standardized independently for each healthy dataset and B-ALL subtype using the mean and standard deviation of the available CLP, ProB, and PreB population means. These scaling parameters were applied to all available populations within the corresponding group. Missing values were not imputed, and zero or undefined standard deviations were replaced with 1. Heatmaps were generated using ComplexHeatmap^47^, with hierarchical clustering of rows and columns maintained in developmental order.

#### Changes in H1 module gene correlations in B-ALL

The healthy *H1-0*- and *H1-10*-associated co-expression modules were examined in B-ALL. Spearman correlations between each H1 gene and its associated module genes were calculated across sample–population pseudobulks independently for each healthy dataset and B-ALL subtype using pairwise-complete observations. Undefined correlation coefficients were excluded.

For each module gene, changes in correlation were quantified relative to the mean of the available healthy correlation coefficients: Δρ = ρ(B-ALL subtype) − mean[ρ(Xpand), ρ(Ainciburu), ρ(Li)]

For the *H1-0* module, genes were classified according to the direction of Δρ in DUX4-R and ZNF384-R B-ALL. For the *H1-10* module, genes were classified as having increased (Δρ > 0.3), decreased (Δρ < −0.3), or unchanged (|Δρ| ≤ 0.3) correlations independently in Hyperdiploid and TCF3::PBX1 B-ALL. TFs were annotated using the JASPAR2024 CORE vertebrate collection^24^.

#### *ZBTB18*–*H1-10* correlations in B-ALL

Associations between *ZBTB18* and *H1-10* expression were assessed using Spearman correlations across patient–population pseudobulks independently for Hyperdiploid and TCF3::PBX1 B-ALL.

#### GO enrichment of H1 module genes with altered correlations in B-ALL

GO overrepresentation analysis was performed using clusterProfiler^41^ and org.Hs.eg.db^43^, with the 14,170 genes represented in the filtered healthy pseudobulk expression matrix as the background universe.

For the *H1-0* module, enrichment was assessed separately for genes classified as having increased correlations in each of *DUX4*-R and *ZNF384*-R B-ALL and for genes with decreased correlations in both subtypes. For the *H1-10* module, enrichment was assessed independently for genes with increased or decreased correlations in Hyperdiploid and *TCF3*::*PBX1* B-ALL using the Δρ thresholds defined above. GO Biological Process terms containing 10–500 genes were tested. Multiple-testing and significance thresholds are specified under Quantification and statistical analysis.

## Quantification and statistical analysis

Statistical procedures, inclusion criteria, and analysis-specific significance thresholds are described in the corresponding subsections of Method details. For pseudobulk analyses, observations corresponded to biological sample–population or patient–population combinations. Developmental expression profiles are presented as population-specific means with LOESS-smoothed trajectories and 95% confidence bands. Where applicable, multiple-testing correction was performed using the Benjamini–Hochberg method. Changes in correlation coefficients (Δρ) were interpreted descriptively rather than as formal tests of differential correlation. Additional statistical details, including sample sizes and significance thresholds, are provided in the corresponding figure legends.

## Acknowledgments

We acknowledge the X-PAND consortium, within which the single-cell multiome dataset (Xpand) used in this study was generated.

---

**Figure S1.**
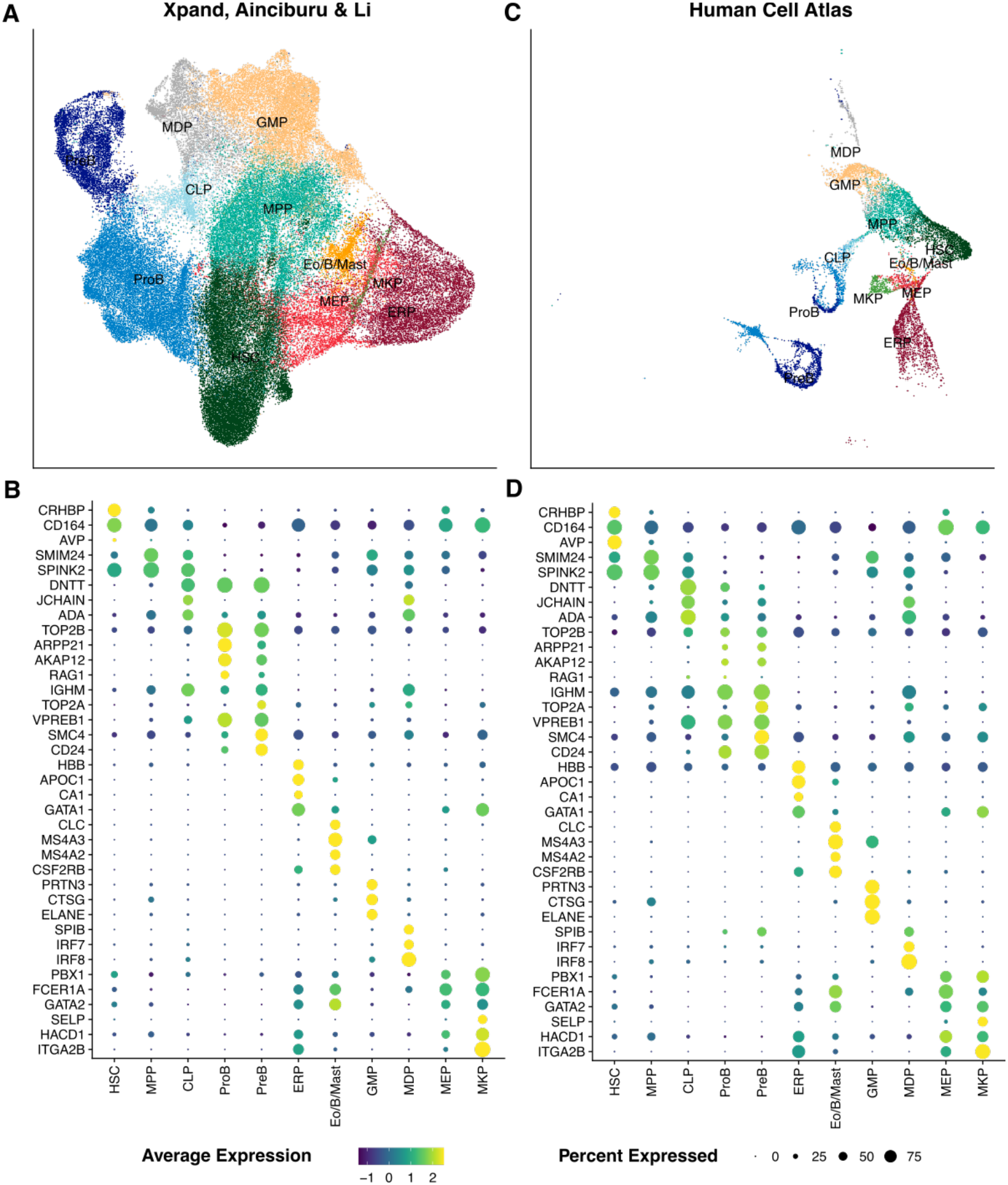
Clustering and annotation of integrated single-cell datasets. (**A**) Uniform manifold approximation and projection (UMAP) of the integrated Xpand ^14^, Ainciburu ^15^, and Li ^16^ datasets. A resolution of 0.2 was used to generate the clusters. (**B**) Dot plot of marker-gene expression used to annotate cell populations in the integrated object. (**C**) UMAP of the Human Cell Atlas (HCA)^17^ dataset. The original cell annotations were harmonized with our annotation scheme using the same cell population markers. (**D**) Dot plot of the same marker genes in the HCA^17^ dataset, used for consistent annotation across both objects. HSC, hematopoietic stem cell; MPP, multipotent progenitor; CLP, common lymphoid progenitor; ProB, pro-B cell; PreB, pre-B cell; MEP, megakaryocyte–erythroid progenitor; ERP, erythroid progenitor; MKP, megakaryocyte progenitor; GMP, granulocyte–monocyte progenitor; Eo/B/Mast, eosinophil/basophil/mast cell progenitor; MDP, monocyte–dendritic progenitor.

**Figure S2.**
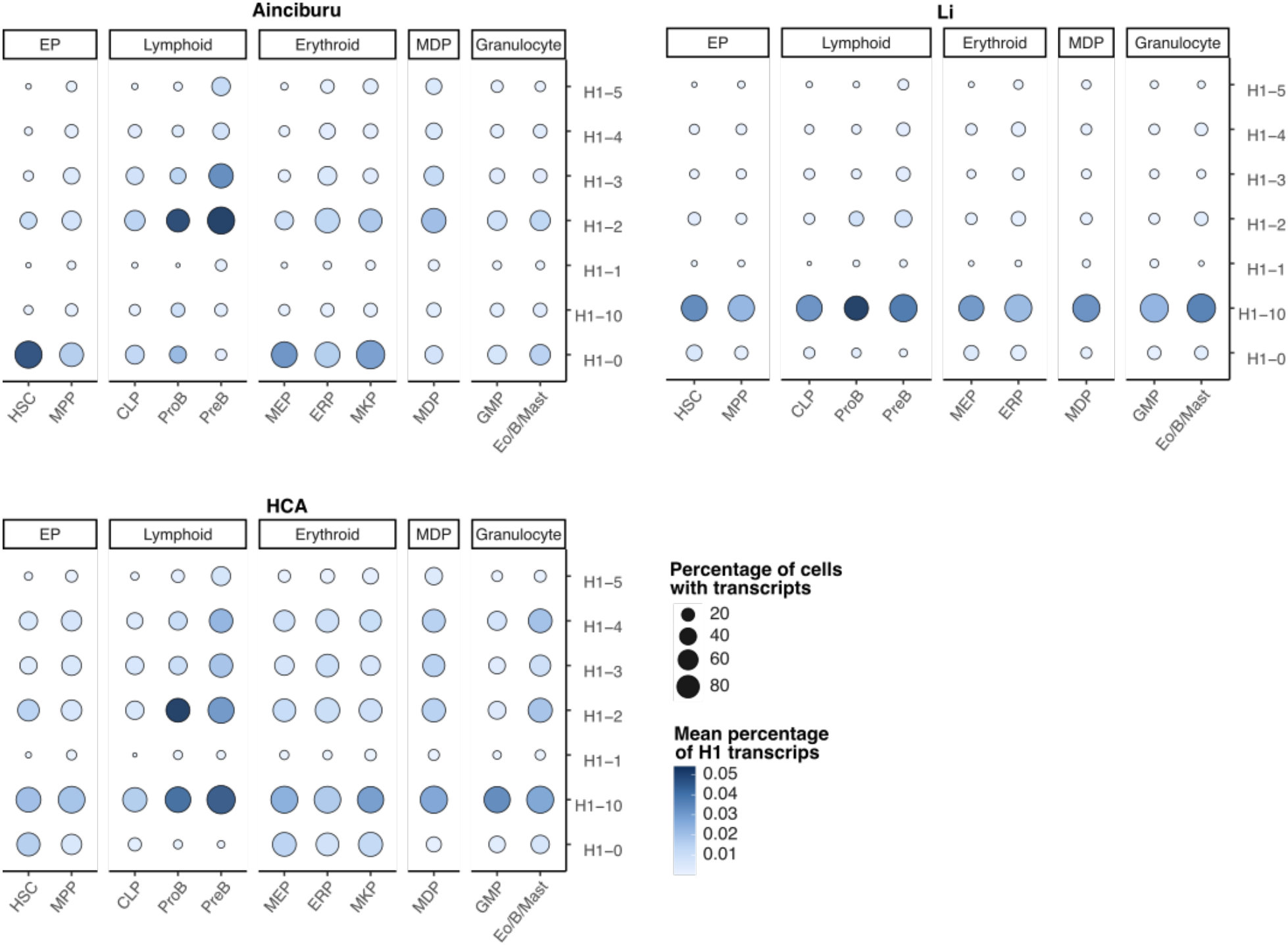
Distribution of H1 counts as a percentage of total counts, non-lymphoid lineages. Dot plot of H1 subtype expression across lineages of hematopoietic cell populations for the Ainciburu^15^, Li^16^ and HCA^17^ datasets. Dot size refers to the percentage of cells expressing each H1 subtype and the mean percentage expression across all cells within each population is given by the color intensity. HCA, Human Cell Atlas; EP, early progenitor; HSC, hematopoietic stem cell; MPP, multipotent progenitor; CLP, common lymphoid progenitor; ProB, pro-B cell; PreB, pre-B cell; MEP, megakaryocyte–erythroid progenitor; ERP, erythroid progenitor; MKP, megakaryocyte progenitor; GMP, granulocyte–monocyte progenitor; MDP, monocyte–dendritic progenitor; Eo/B/Mast, eosinophil/basophil/mast cell progenitor.

**Figure S3.**
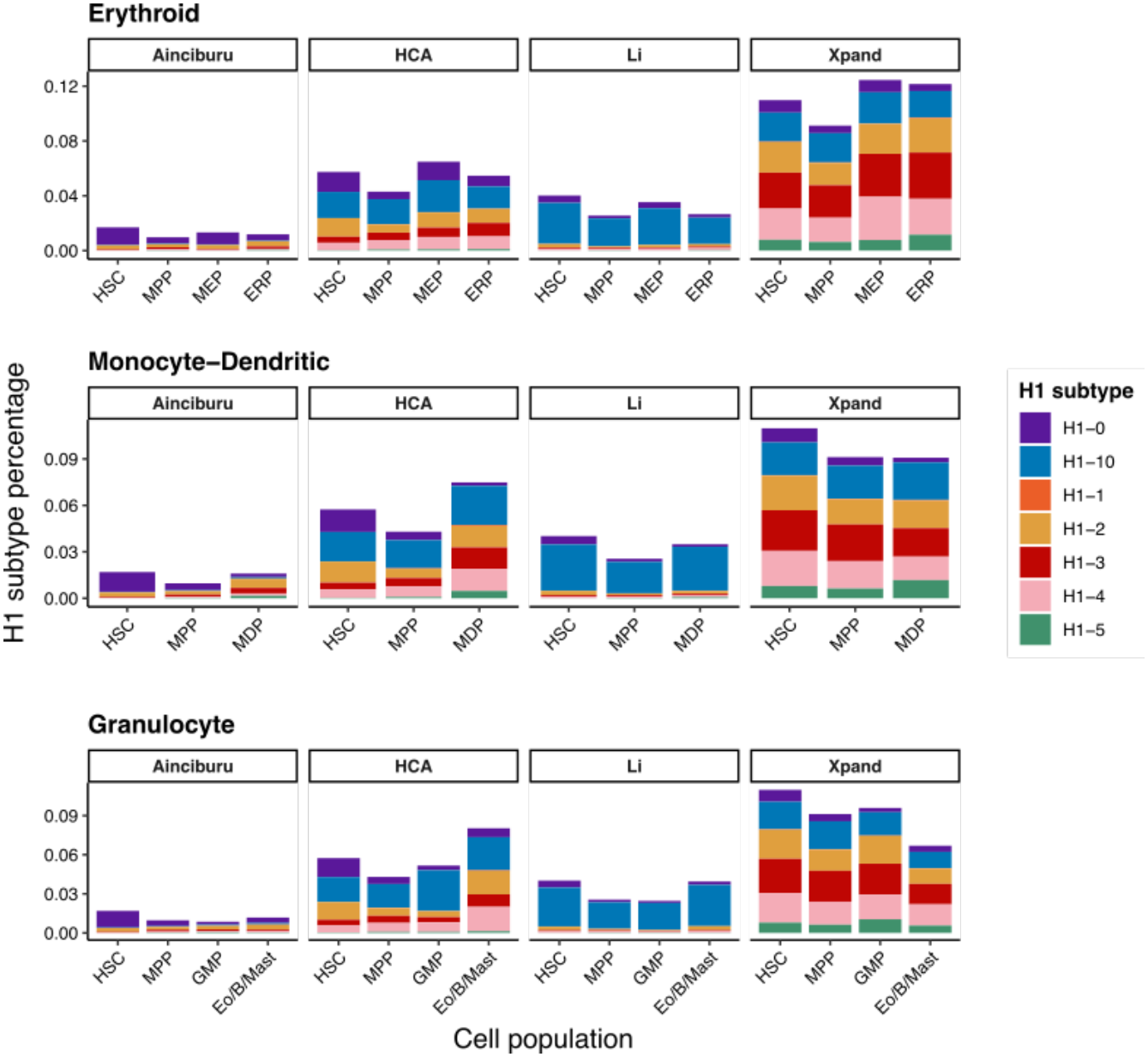
Variation in the percentage of H1 counts along differentiation, non-lymphoid lineages. Mean percentage of transcript counts attributable to each H1 subtype across the erythroid, monocyte-dendritic, and granulocyte lineages, shown separately for each of the four datasets. HCA, Human Cell Atlas; HSC, hematopoietic stem cell; MPP, multipotent progenitor; MEP, megakaryocyte–erythroid progenitor; ERP, erythroid progenitor; MDP, monocyte–dendritic progenitor; GMP, granulocyte–monocyte progenitor; Eo/B/Mast, eosinophil/basophil/mast cell progenitor.

**Figure S4.**
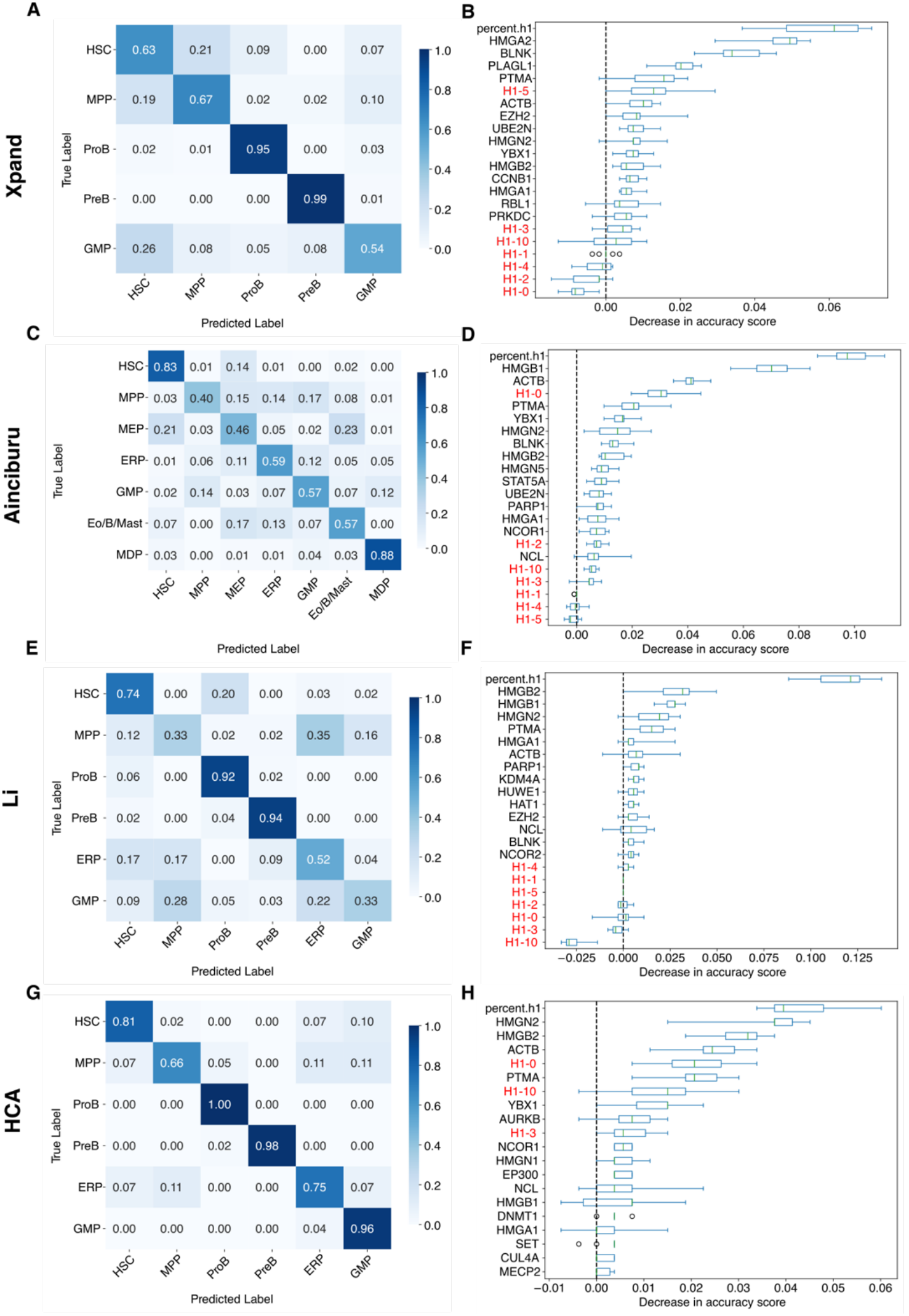
H1 predictive power across datasets on early hematopoietic differentiation. (**A, C, E, and G**) Row-normalized confusion matrices for random forest classifiers trained independently on the Xpand^14^ (A), Ainciburu et al.^15^ (C), Li et al. ^16^ (E), and Human Cell Atlas (HCA) ^17^ (G) datasets. Rows indicate the true cell identities, columns indicate the predicted identities, and values represent the proportion of cells assigned to each predicted population. (B, D, F, and H) Permutation feature importance for the corresponding classifiers, quantified as the decrease in classification accuracy after permutation of each feature. Individual H1 genes are highlighted in red. HSC, hematopoietic stem cell; MPP, multipotent progenitor; ProB, pro-B cell; PreB, pre-B cell; MEP, megakaryocyte–erythroid progenitor; ERP, erythroid progenitor; GMP, granulocyte–monocyte progenitor; Eo/B/Mast, eosinophil/basophil/mast cell progenitor; MDP, monocyte–dendritic progenitor; percent.h1, percentage of total detected transcript counts attributable to the seven H1 genes.

**Figure S5.**
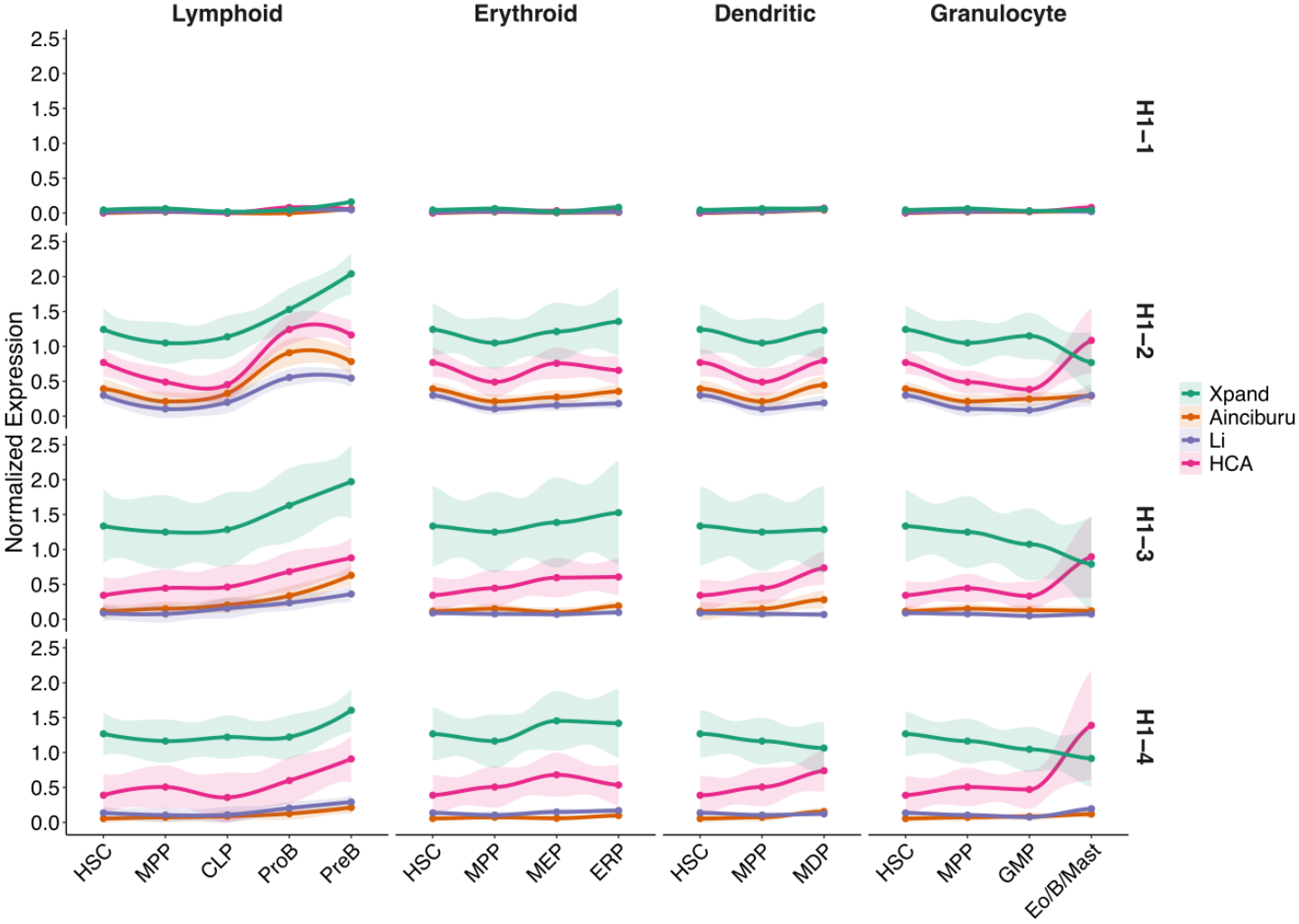
Dynamic expression of H1 subtypes across hematopoietic lineages. Log-normalized expression of H1 subtypes *H1-1, H1-2, H1-3* and *H1-4* across the Lymphoid, Erythroid, Dendritic and Granulocyte lineages. Lines represent the mean expression across samples within each dataset, and ribbons indicate the 95% confidence interval around the fitted curves. HCA, Human Cell Atlas; HSC, hematopoietic stem cell; MPP, multipotent progenitor; CLP, common lymphoid progenitor; ProB, pro-B cell; PreB, pre-B cell; MEP, megakaryocyte–erythroid progenitor; ERP, erythroid progenitor; MDP, monocyte–dendritic progenitor; GMP, granulocyte–monocyte progenitor; Eo/B/Mast, eosinophil/basophil/mast cell progenitor.

**Figure S6.**
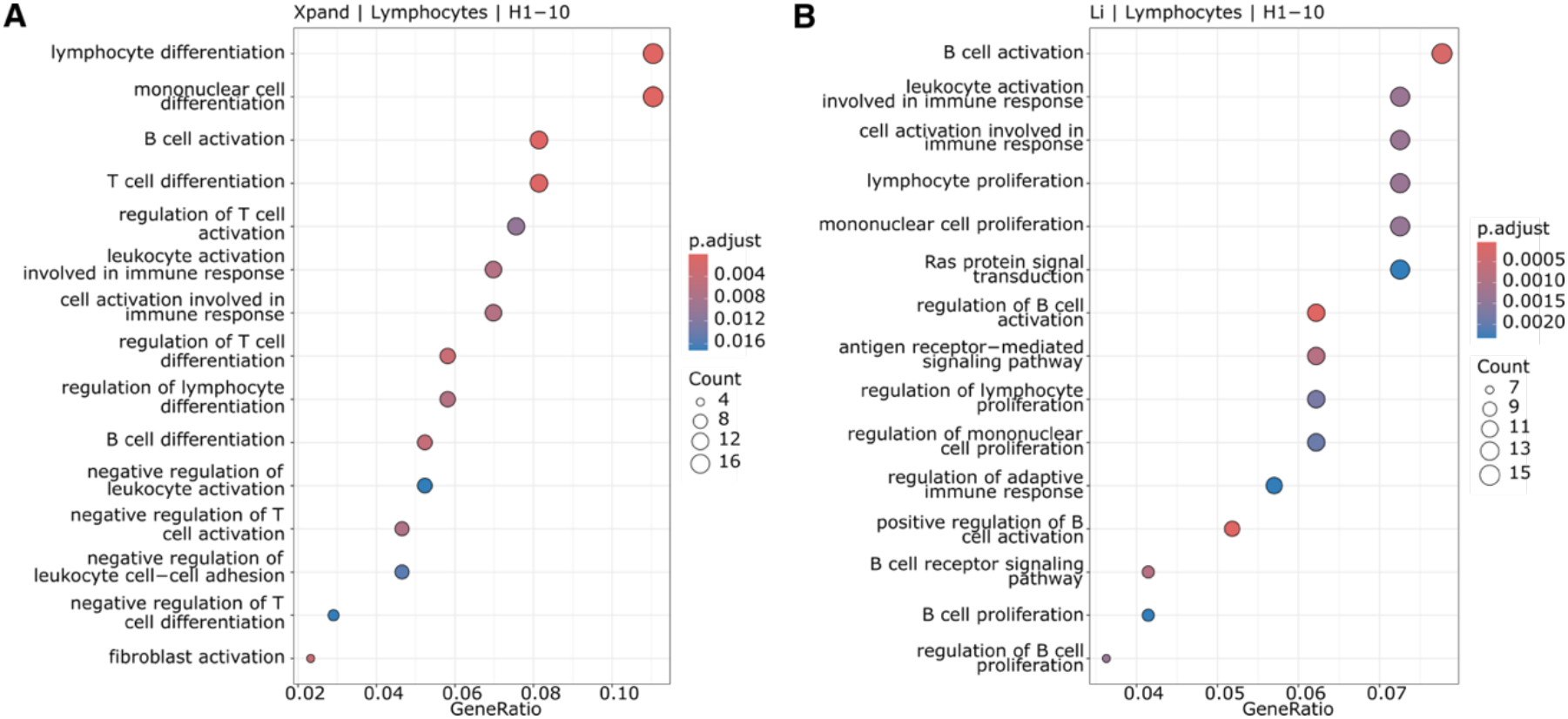
*H1-10* is co-regulated with genes relevant to lymphoid cell population development. Gene Ontology overrepresentation analysis of the *H1-10* co-expression module computed on the lymphoid cell populations of the Xpand ^14^ (A) and Li^16^ (B) datasets. The corresponding modules computed in the Ainciburu^15^ and Human Cell Atlas^17^ datasets showed no significant enrichment.

**Figure S7.**
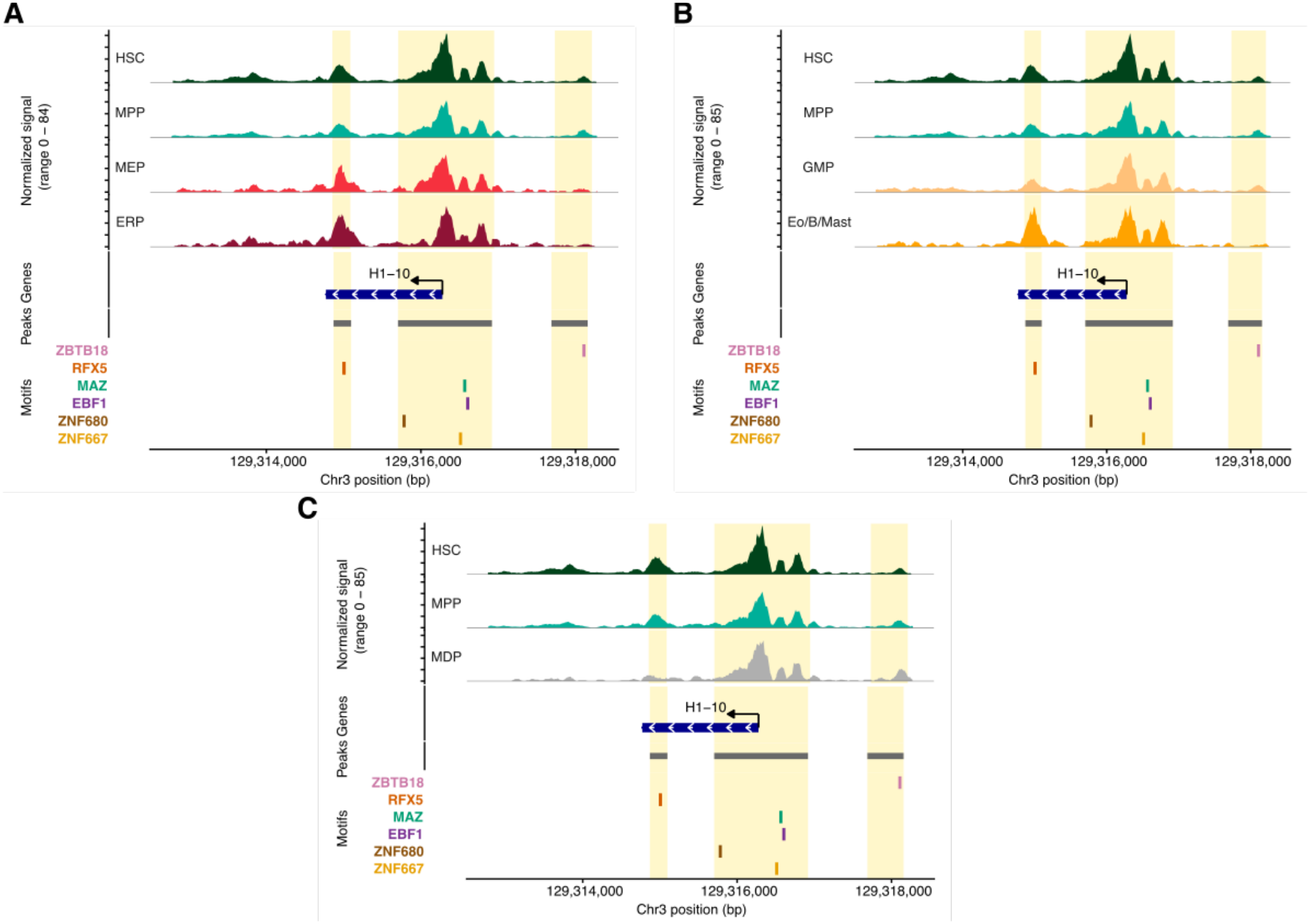
Chromatin accessibility at the *H1-10* locus along non-lymphoid hematopoietic lineages. Normalized assay for transposase-accessible chromatin (ATAC) fragment coverage at the *H1-10* locus in the Xpand^14^ single-cell multiome data for the erythroid (HSC, MPP, MEP, ERP) (A), granulocyte (HSC, MPP, GMP, Eo/B/Mast) (B), and monocyte–dendritic (HSC, MPP, MDP) (C) lineages. Below the coverage tracks, each panel shows the *H1-10* gene, with the arrow marking the transcription start site (TSS) and direction of transcription (minus strand); the called peaks (downstream, promoter, and upstream), also highlighted in yellow across all tracks; and the predicted motif sites of the six transcription factors (TFs) shown in Figure 3E (*ZBTB18, RFX5, MAZ, EBF1, ZNF680,* and *ZNF667*) that lie within these peaks. Coverage is scaled to a common range within each panel (0–84 in A; 0–85 in B and C). Genomic coordinates are given for chromosome 3 (GRCh38).

**Figure S8.**
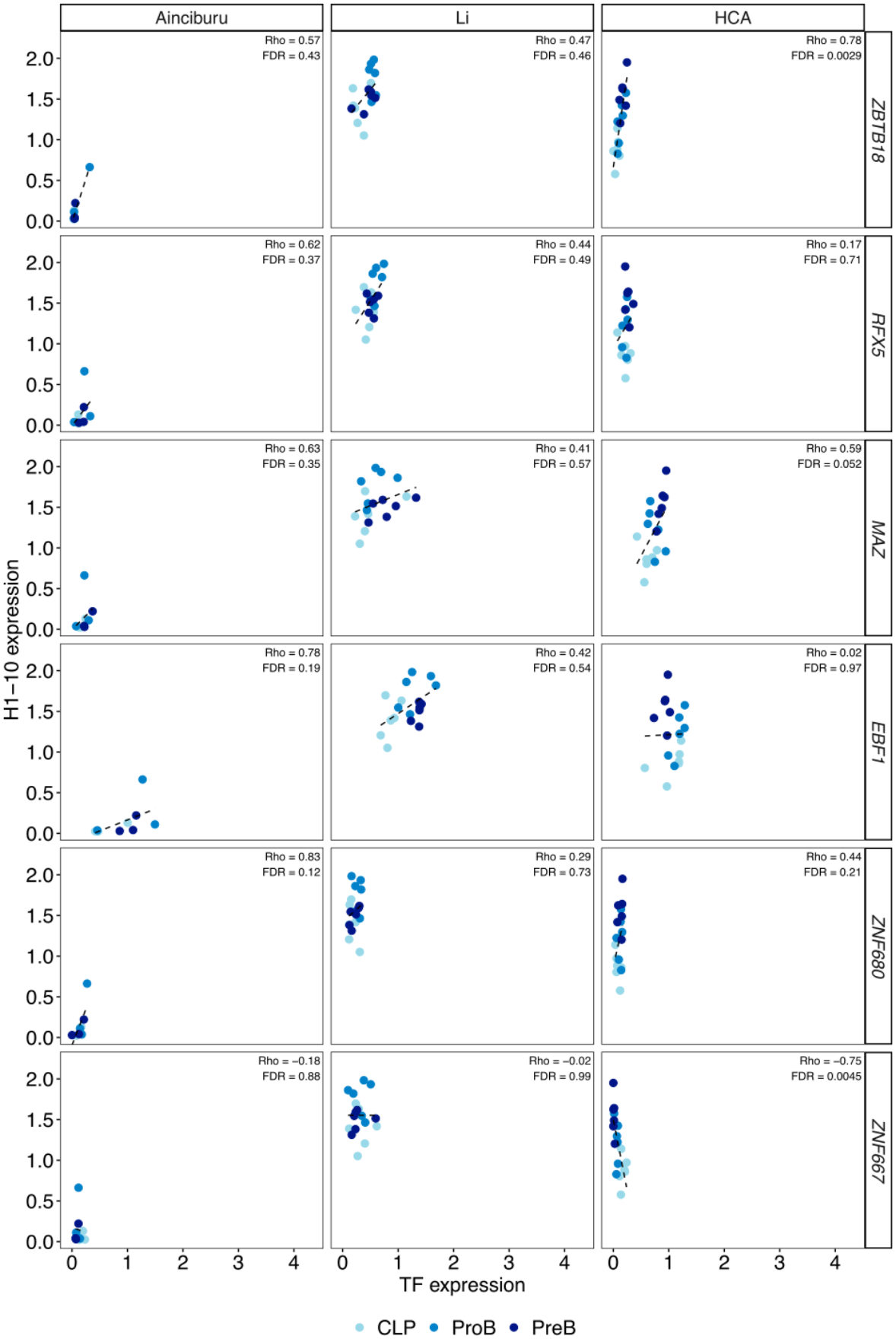
Correlation between *H1-10* and selected transcription factors in Ainciburu, Li, and HCA datasets. *H1-10* pseudobulk expression plotted against the expression of the transcription factors (TFs) highlighted in Figures 3C and **3E** (*ZBTB18*, *RFX5*, *MAZ*, *EBF1*, *ZNF680* and *ZNF667*; rows) in CLP, ProB and PreB from the Ainciburu^15^ , Li ^16^ , and Human Cell Atlas^17^ (HCA) datasets (columns). Each point is one sample × cell population pseudobulk, colored by cell population. Expression values are log-normalised. The dashed line shows the linear fit. The Spearman rank-correlation coefficient (ρ) and false discovery rate (FDR) are indicated in each panel. CLP, common lymphoid progenitor; ProB, pro-B cell; PreB, pre-B cell.

**Figure S9.**
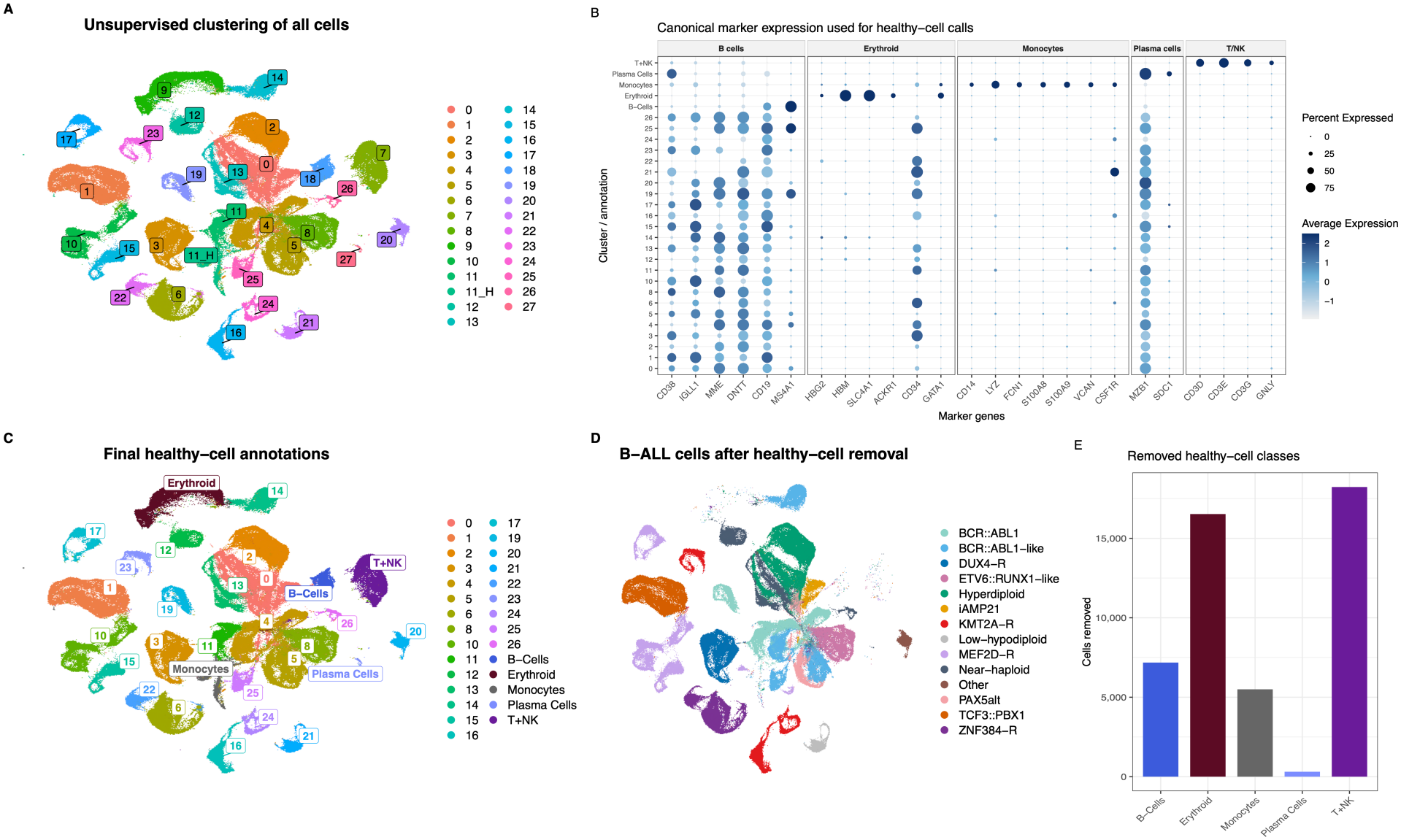
Identification and removal of non-malignant hematopoietic populations from the B-cell acute lymphoblastic leukemia (B-ALL) dataset. (A) Uniform manifold approximation and projection (UMAP) of all cells from the selected diagnostic bone marrow B-ALL samples following unsupervised clustering. (B) Dot plot of canonical lineage-marker expression used to identify non-malignant hematopoietic populations, including B cells, erythroid cells, monocytes, plasma cells, and T/NK cells. Dot size indicates the percentage of cells expressing each marker, and color indicates average expression. (C) UMAP showing the final annotation of non-malignant hematopoietic populations identified for removal. (D) UMAP of the retained malignant B-ALL compartment after exclusion of the annotated non-malignant populations, colored by molecular subtype. (E) Number of cells removed for each non-malignant cell class. -R, rearranged; iAMP21, intrachromosomal amplification of chromosome 21; *PAX5*alt, *PAX5*-altered.

**Figure S10.**
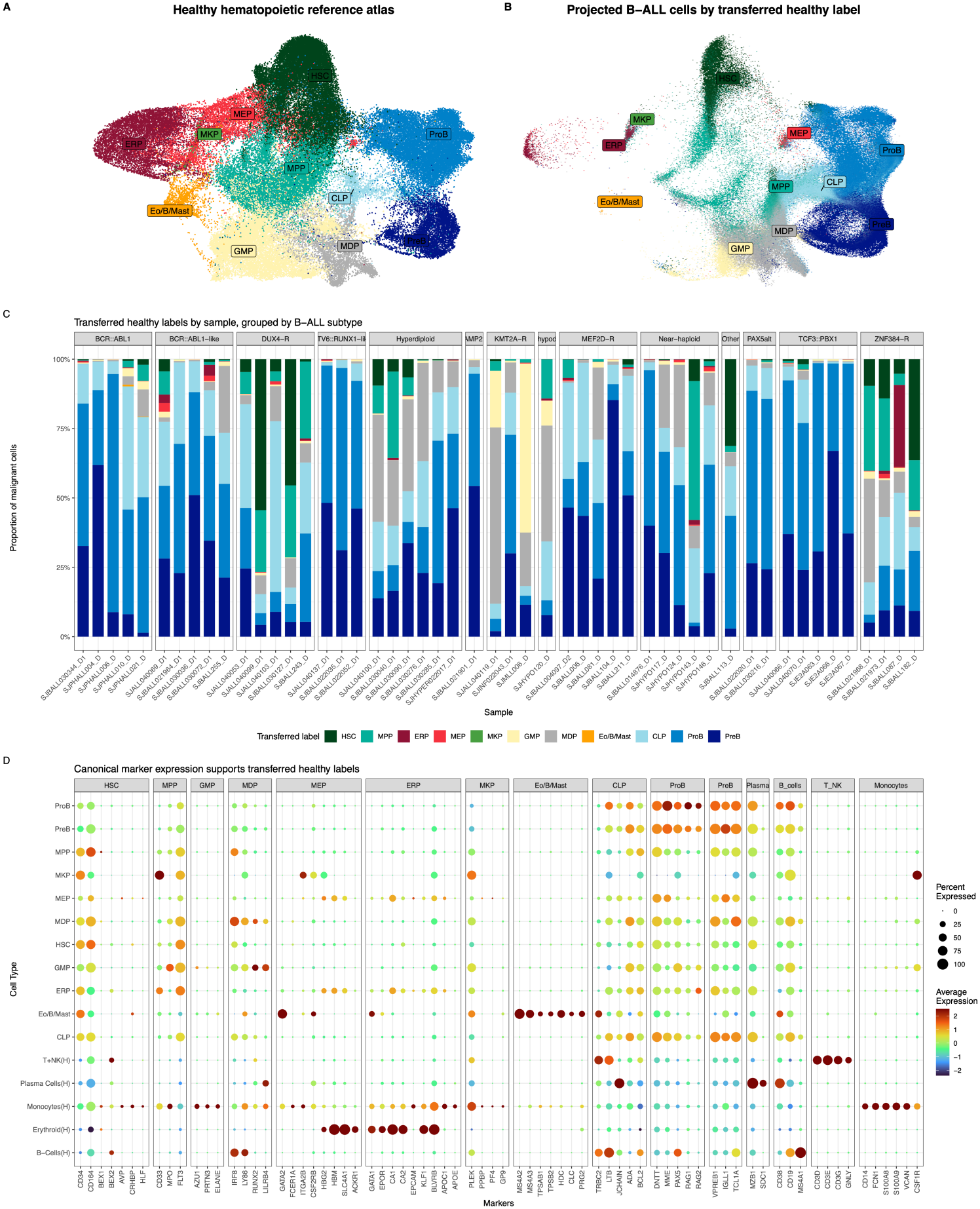
Projection of malignant B-cell acute lymphoblastic leukemia cells onto the healthy hematopoietic reference. (**A**) Uniform manifold approximation and projection (UMAP) of the integrated healthy hematopoietic reference generated from the Xpand ^14^, Ainciburu ^15^, and Li ^16^ datasets and annotated by developmental population. (**B**) Projection of malignant B-cell acute lymphoblastic leukemia (B-ALL) cells onto the healthy reference, colored according to the transferred developmental label. (**C**) Distribution of transferred developmental labels across individual B-ALL samples, grouped by molecular subtype. Each stacked bar represents one diagnostic sample and shows the proportion of malignant cells assigned to each reference population. (**D**) Dot plot of canonical marker-gene expression across the transferred developmental labels and the non-malignant hematopoietic populations identified in the B-ALL dataset. Dot size indicates the percentage of cells expressing each marker, and color indicates average expression. HSC, hematopoietic stem cell; MPP, multipotent progenitor; CLP, common lymphoid progenitor; ProB, pro-B cell; PreB, pre-B cell; MEP, megakaryocyte–erythroid progenitor; ERP, erythroid progenitor; MKP, megakaryocyte progenitor; GMP, granulocyte–monocyte progenitor; MDP, monocyte–dendritic progenitor; Eo/B/Mast, eosinophil/basophil/mast cell progenitor; T/NK, T-cell/natural killer-cell population; iAMP21, intrachromosomal amplification of chromosome 21; *PAX5*alt, *PAX5*-altered; -R, rearranged.

**Figure S11.**
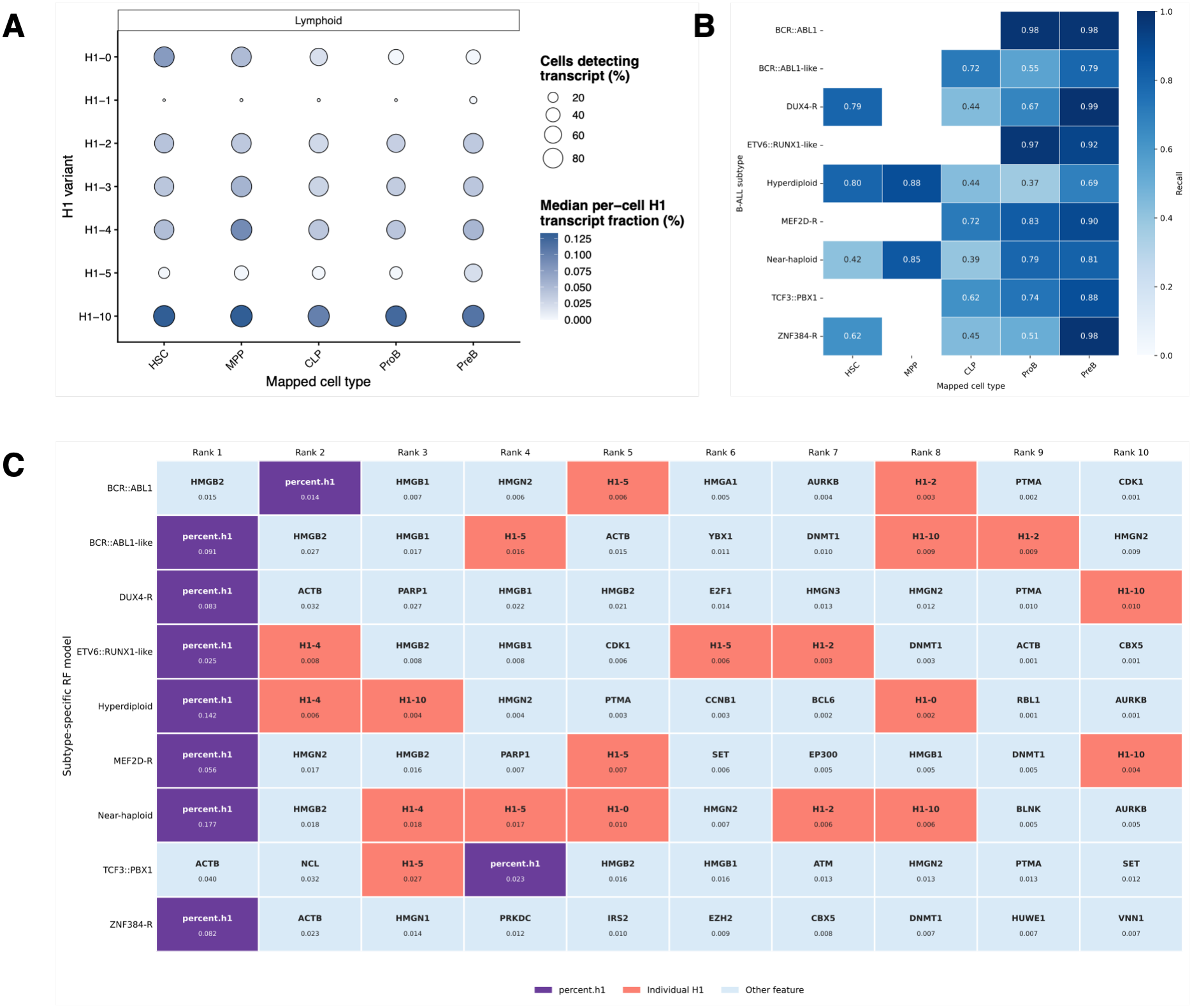
Detection and abundance of individual H1 transcripts and subtype-specific random forest analyses in B-cell acute lymphoblastic leukemia. (A) Detection frequency and median per-cell abundance of individual H1 transcripts across reference-mapped cell types in diagnostic B-cell acute lymphoblastic leukemia (B-ALL) samples pooled across molecular subtypes. Dot size indicates the percentage of cells with detectable expression of each transcript, and color indicates the median percentage of total RNA counts contributed by that transcript. Black outlines aid visualization of transcripts detected in few cells. (B) Recall of reference-mapped cell-type labels from random forest (RF) classifiers trained separately within each B-ALL molecular subtype. Models were trained using cells in the top decile of percent.h1 within each mapped cell type. Cell types represented by more than 100 cells were retained, and models were fitted only when at least two eligible cell types were available. Rows represent B-ALL molecular subtypes, columns represent mapped cell types, and values indicate recall in the held-out test set. Blank cells indicate cell types that were not included in a given subtype-specific model. (C) Ten highest-ranked predictors of mapped cell identity in each RF model, ordered by mean permutation importance. Values within tiles indicate the mean decrease in test accuracy following permutation of each feature. Purple tiles denote percent.h1, orange tiles denote individual H1 transcripts, and pale-blue tiles denote other predictors. Rank 1 indicates the largest mean permutation importance within a model. *KMT2A*-rearranged (*KMT2A*-R) B-ALL is omitted from (B) and (C) because only one mapped cell type, PreB, contained more than 100 cells; therefore, an RF model could not be fitted. HSC, hematopoietic stem cell; MPP, multipotent progenitor; CLP, common lymphoid progenitor; ProB, pro-B cell; PreB, pre-B cell; -R, rearranged; percent.h1, percentage of total detected transcript counts attributable to the seven H1 genes.

**Figure S12.**
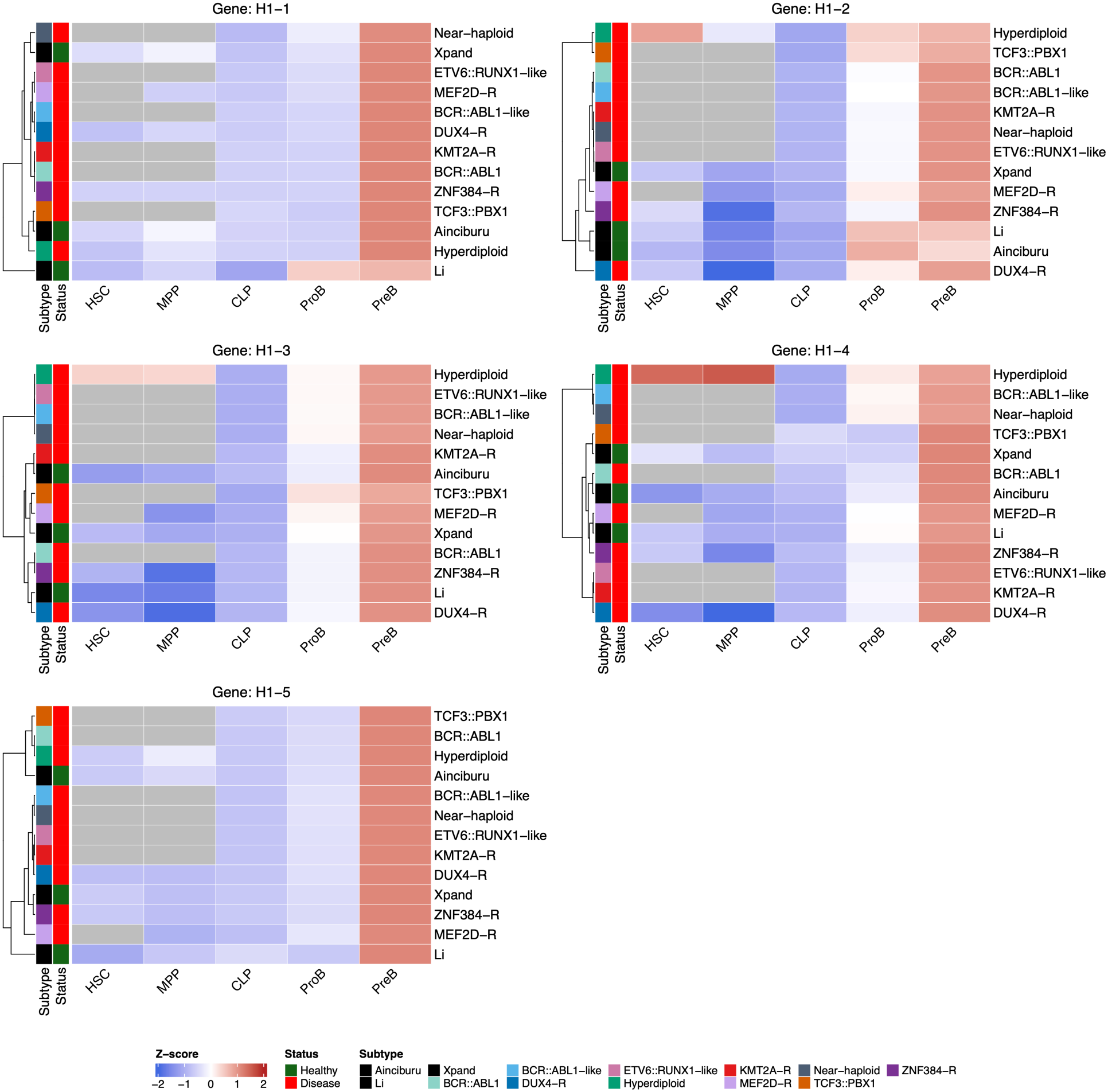
Reference-aligned expression profiles of cell-cycle-dependent (CCD) H1 subtypes across healthy hematopoiesis and B-cell acute lymphoblastic leukemia (B-ALL). Heatmaps show the developmental expression profiles of the cell-cycle-dependent H1 genes *H1-1*, *H1-2*, *H1-3*, *H1-4*, and *H1-5* across healthy hematopoietic datasets and B-ALL subtypes. Columns represent the HSC, MPP, CLP, ProB, and PreB developmental populations, and rows represent healthy datasets or B-ALL subtypes. Expression values were standardized separately for each gene using the mean and standard deviation calculated from healthy CLP, ProB, and PreB pseudobulk profiles. Annotation bars indicate disease status and healthy dataset or B-ALL subtype. Rows were hierarchically clustered separately for each H1 gene. HSC, hematopoietic stem cell; MPP, multipotent progenitor; CLP, common lymphoid progenitor; ProB, pro-B cell; PreB, pre-B cell; -R, rearranged.

**Figure S13.**
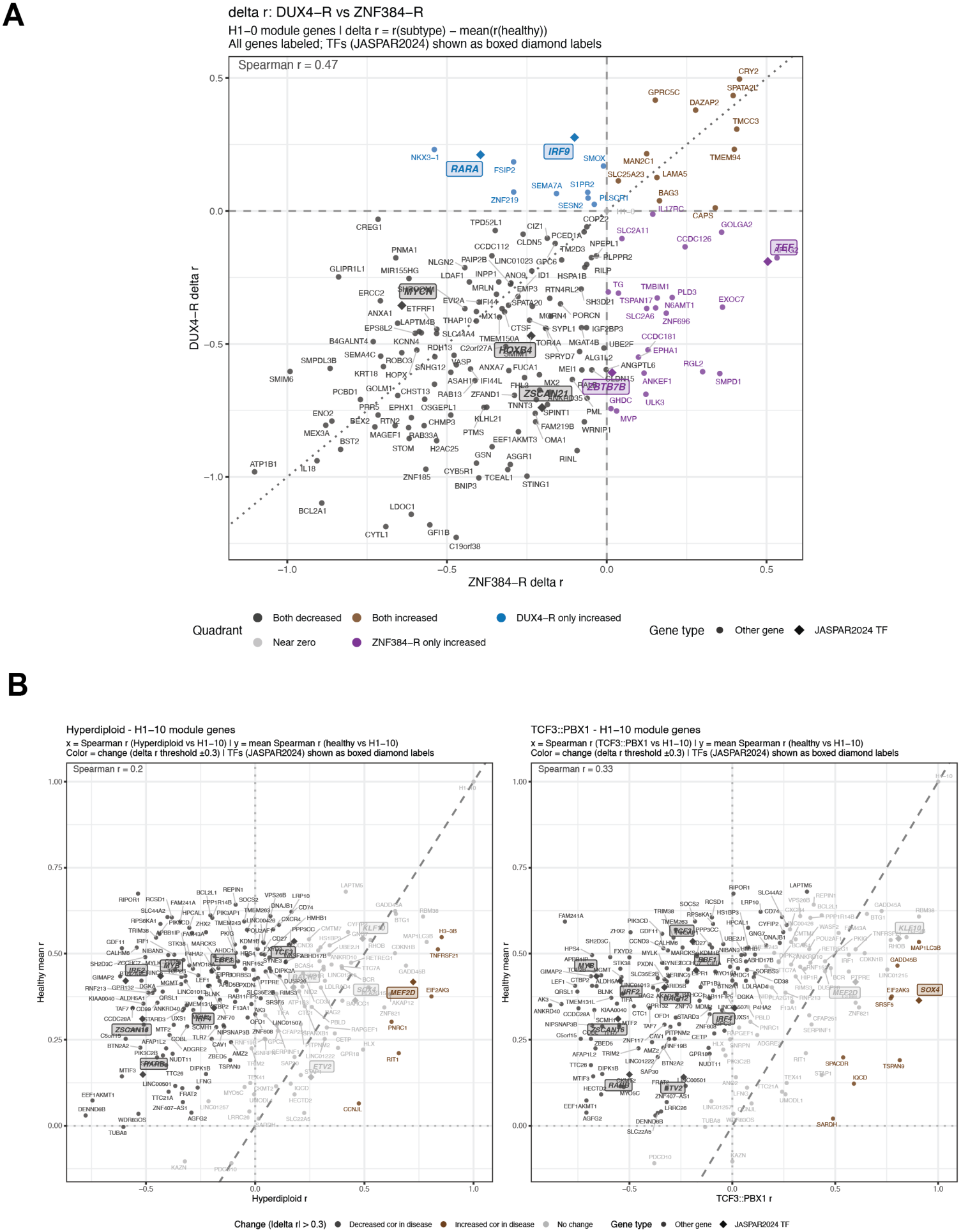
Gene-level changes in H1-associated co-expression modules across selected B-cell acute lymphoblastic leukemia (B-ALL) subtypes. (A) Comparison of changes in the coordination of genes in the healthy *H1-0* co-expression module between *DUX4*-R and *ZNF384*-R B-ALL. For each module gene, the change in Spearman correlation was calculated as Δρ = ρ(B-ALL subtype) − mean[ρ(Xpand), ρ(Ainciburu), ρ(Li)]. The x- and y-axes show Δρ for *ZNF384*-R and *DUX4*-R, respectively. Genes are classified according to whether their correlations with *H1-0* decreased in both subtypes, increased in both subtypes, increased specifically in *DUX4*-R, increased specifically in *ZNF384*-R, or remained near zero. The dashed diagonal indicates equal changes in the two subtypes. All genes are labeled, and transcription factors (TFs) from the JASPAR 2024 CORE vertebrate collection are indicated by boxed diamond labels. (B) Comparison of healthy and disease-associated correlations between *H1-10* and genes in its healthy co-expression module in Hyperdiploid (left) and *TCF3::PBX1* (right) B-ALL. For each module gene, the x-axis shows its Spearman correlation with *H1-10* in the indicated B-ALL subtype, and the y-axis shows the mean corresponding correlation across the Xpand ^14^, Ainciburu ^15^, and Li ^16^ healthy datasets. Dashed diagonal reference lines indicate equal correlation and the |Δρ| = 0.3 thresholds used to classify genes as having decreased, increased, or unchanged coordination in B-ALL. TFs from the JASPAR 2024 CORE vertebrate collection are indicated by boxed diamond labels. -R, rearranged; ρ, Spearman rank-correlation coefficient.

**Figure S14.**
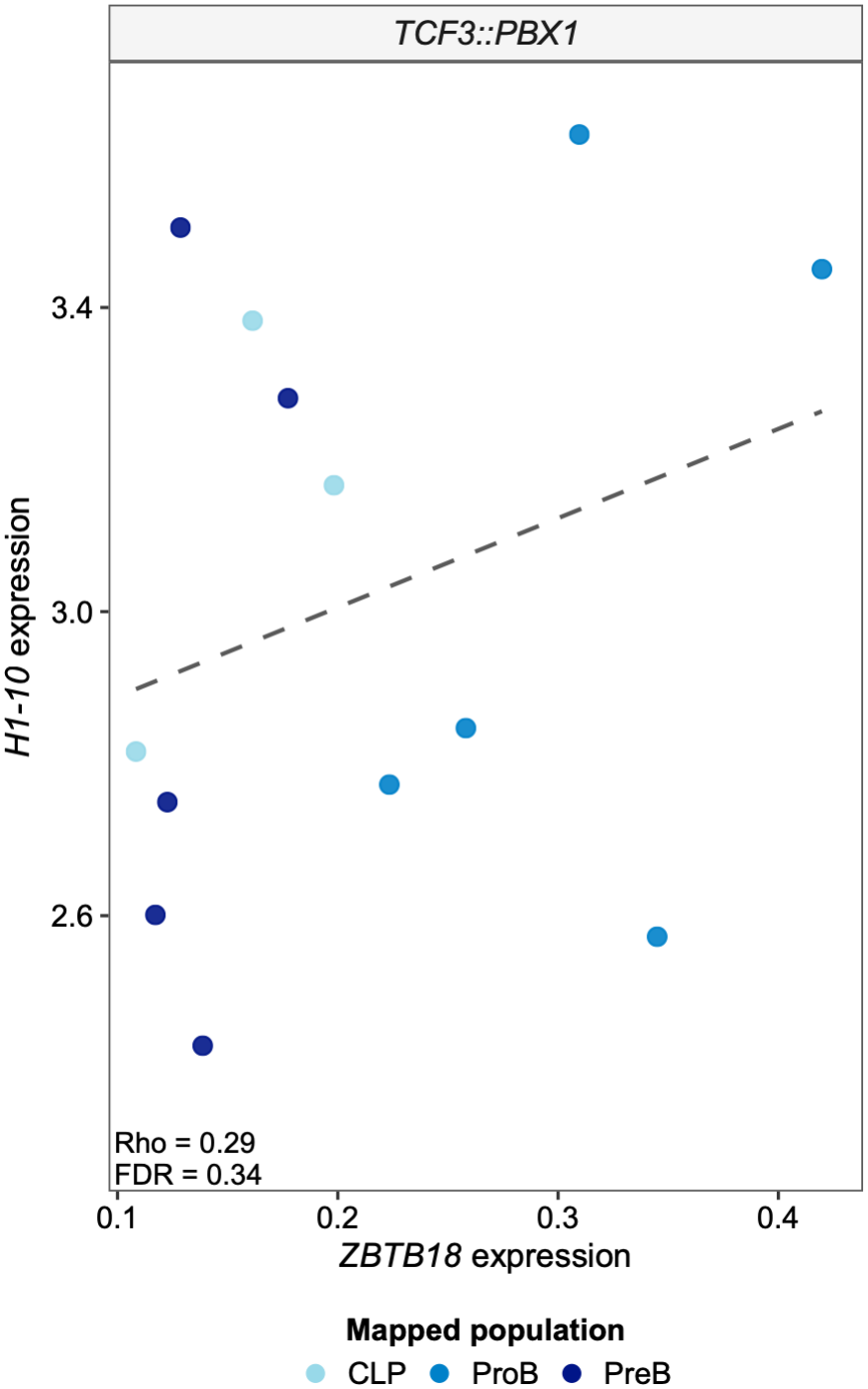
Correlation between *ZBTB18* and *H1-10* expression in *TCF3*::PBX1 B-ALL. Log-normalized pseudobulk expression of *H1-10* plotted against that of *ZBTB18* in malignant cells from *TCF3*::*PBX1* B-cell acute lymphoblastic leukemia (B-ALL) mapped onto the healthy hematopoietic reference. Each point represents a patient × mapped-population pseudobulk, colored according to its assigned population: common lymphoid progenitor (CLP), pro-B cell (ProB), or pre-B cell (PreB). The dashed line represents the linear fit. The Spearman correlation coefficient (ρ) and Benjamini–Hochberg-adjusted false discovery rate (FDR) are indicated.

**Supplementary Table 1.** Characteristics of the human bone marrow single-cell datasets analyzed in this study. Summary of disease status, cell selection and enrichment strategies, library preparation and sequencing technologies, sample numbers, demographic characteristics, and number of cells retained after quality control for the four healthy hematopoietic datasets (Xpand, Ainciburu et al., Li et al., and HCA) and the B-ALL dataset (Iacobucci et al.). Xpand, Ainciburu, and Li comprise CD34⁺-enriched hematopoietic populations, whereas HCA additionally includes mature hematopoietic populations. The B-ALL cohort comprises diagnostic bone marrow samples from pediatric patients. All reported characteristics correspond to the samples selected for analysis in this study. Dataset accession numbers and access links are provided in the key resources table. ATAC, assay for transposase-accessible chromatin; B-ALL, B-cell acute lymphoblastic leukemia; BM, bone marrow; F, female; FACS, fluorescence-activated cell sorting; HCA, Human Cell Atlas; M, male; QC, quality control; scRNA-seq, single-cell RNA sequencing.

| **Dataset** | **Disease status** | **Cell selection** | **Library preparation and sequencing** | **Samples (n)** | **Median age, years (range)** | **Cells after QC** |
|---|---|---|---|---|---|---|
| Xpand | Healthy | CD34+ cells sorted by FACS | Chromium Next GEM Single Cell Multiome ATAC + Gene Expression; Illumina NextSeq 2000 | 5 | 23 (21–24) | 23,466 |
| Ainciburu et al. | Healthy | CD34+ cells sorted by FACS | Chromium Next GEM; Illumina NextSeq 500 | 6 | 36 (20–74) | 46,842 |
| Li et al. | Healthy | CD34+ cells sorted by FACS | inDrop; Illumina NextSeq 500 | 14 | 34 (2–77) | 16,980 |
| Human Cell Atlas (HCA) | Healthy | CD34+, CD4+, CD8+, CD14+, and CD16+ cells sorted by FACS | 10x Genomics Chromium platform (droplet-based scRNA-seq) | 8 | 34 (26–52) | 101,587 |
| Iacobucci et al. | B-ALL | Cryopreserved BM mononuclear cells subjected to dead cell removal (Miltenyi Biotec) | 10x Genomics Chromium Next GEM Single Cell 5′ v2; Illumina NovaSeq 6000 | 51<sup>a</sup> | 7.9 (0.8–15) | 349,769<sup>a</sup> |

<sup>a</sup> Of the 89 samples in the original Iacobucci et al. dataset, 51 diagnostic pediatric BM samples were selected, comprising 509,101 cells before QC. Following QC, 349,769 cells remained, of which 302,020 were retained as putative malignant cells after removal of non-malignant populations. Subsequent inclusion criteria yielded 46 patients across ten B-ALL molecular subtypes for subtype-level expression analyses.

**Supplementary Table 2.** Predictor panel used for random forest classification. H1-associated genes used as predictors, with their reported relationship to H1 and the H1 variants involved. PTM, post-translational modification.

| **Gene symbol** | **Function** | **Interacting H1** |
|---|---|---|
| *ATM* | Physical interaction | H1-2 |
| *AURKB* | PTM | H1-4 |
| *BAK1* | Physical interaction | H1-2 |
| *BANF1* | Physical interaction | H1-1 |
| *CBX5* | Physical interaction | H1-4 |
| *CCNB1* | Physical interaction | All H1 |
| *CDK1* | PTM | All H1 |
| *CDK2* | PTM | H1-4 |
| *CDK9* | PTM | H1-4 |
| *CUL4A* | Physical interaction | H1-2 |
| *DFFB* | Physical interaction | All H1 |
| *DNMT1* | PTM | H1-3 |
| *DNMT3B* | PTM | H1-3 |
| *E2F1* | Physical interaction | H1-2 |
| *EHMT2* | PTM | H1-4 |
| *EP300* | PTM | H1-4 |
| *EZH2* | PTM | H1-4 |
| *HAT1* | PTM | H1-4 |
| *HDAC3* | Physical interaction | H1-3 |
| *HMGA1* | Binding competitor | All H1 |
| *HMGA2* | Binding competitor | All H1 |
| *HMGB1* | Binding competitor | All H1 |
| *HMGB2* | Binding competitor | All H1 |
| *HMGB3* | Binding competitor | All H1 |
| *HMGN1* | Binding competitor | All H1 |
| *HMGN2* | Binding competitor | All H1 |
| *HMGN3* | Binding competitor | All H1 |
| *HMGN4* | Binding competitor | All H1 |
| *HMGN5* | Binding competitor | All H1 |
| *HUWE1* | PTM | H1-2 |
| *KAT2B* | PTM | H1-4 |
| *KAT8* | Physical interaction | All H1 |
| *KDM4A* | Physical interaction | H1-4 |
| *L3MBTL1* | PTM | All H1 |
| *MECP2* | Binding competitor | All H1 |
| *MSX1* | PTM | H1-5 |
| *NCKAP1* | H1 eviction | H1-0 |
| *NCL* | H1 eviction | All H1 |
| *NCOR1* | H1 eviction | H1-3 |
| *NCOR2* | H1 eviction | H1-3 |
| *PAF1* | Physical interaction | H1-2 |
| *PARP1* | PTM | H1-2 |
| *PARP3* | PTM | H1-2 |
| *PCGF3* | Physical interaction | H1-10 |
| *PRKACA* | PTM | H1-4 |
| *PRKDC* | PTM | H1-2 |
| *PTMA* | H1 eviction | All H1 |
| *PURA* | PTM | H1-2 |
| *RBL1* | Physical interaction | H1-2 |
| *RNF168* | PTM | H1-2 |
| *RNF8* | PTM | H1-2 |
| *SET* | Physical interaction | H1-0 |
| *SETD7* | PTM | H1-3 |
| *SIRT1* | PTM | H1-4 |
| *STAT5A* | PTM | All H1 |
| *SUV39H1* | Physical interaction | H1-4 |
| *TAF1* | PTM | H1-4 |
| *TAF1B* | H1 eviction | H1-0 |
| *TP53* | Physical interaction | H1-2 |
| *UBE2N* | PTM | H1-10 |
| *YBX1* | Physical interaction | H1-2 |

## Notes

https://ega-archive.org/studies/EGAS50000000750

https://www.ncbi.nlm.nih.gov/geo/query/acc.cgi?acc=GSE180298

https://www.ncbi.nlm.nih.gov/geo/query/acc.cgi?acc=GSE189161

https://explore.data.humancellatlas.org/projects/cc95ff89-2e68-4a08-a234-480eca21ce79/project-matrices

### Competing Interest Statement

The authors have declared no competing interest.

